# Four decades of virulence phenotypes and genomes reveal the evolutionary processes that shape resistance-breaking variants of the lettuce downy mildew pathogen *Bremia lactucae*

**DOI:** 10.64898/2026.12.25.776141

**Authors:** Kyungyong Seong, Charlotte Acharya, Johan Schut, Diederik Smilde, Keri Cavanaugh, Kyle Fletcher, Huaqin Xu, Mary Zischke, Erik Legg, Domingo Zungri, Oswaldo Ochoa, Ashely Bell, Juliana Gil, Cayla Tsuchida, Melodie Najarro, Aubrey Kenefick, Emma Deuitch, Frank Martin, Richard Michelmore

## Abstract

Downy mildew, caused by the obligately biotrophic oomycete *Bremia lactucae*, remains a major disease of lettuce worldwide. Numerous resistance genes have been deployed, yet many have been rapidly rendered ineffective by changes in pathogen virulence. To understand how pathogen populations repeatedly overcome host resistance, we integrated four decades of virulence phenotyping data from over 10,000 isolates with whole-genome sequencing of approximately 200 isolates, mostly originating from Europe and the western U.S. Comparative analyses indicated that European isolates encompassed a broader range of distinct virulence phenotypes and greater genomic diversity, whereas U.S. isolates carried a more restricted subset of the sampled ancestry, consistent with population bottlenecks, and exhibited stronger multilocus associations. Genomic relationships among isolates supported predominant clonal dissemination within continents and several intercontinental migrations. Most allelic variation observed in U.S. isolates several decades ago was still present in contemporary populations. Virulence profiles, however, changed over time, partly reflecting shifts in host-associated selection, with resistance gene deployment frequently resulting in increases in corresponding virulence frequencies. Such selection likely drove the coincidental expansion of isolates with the rarer B₁ mating type that carried a virulence profile advantageous against newly deployed resistance genes, consequentially increasing opportunities for sexual recombination. Genetic diversification also occurred through multiple processes operating during asexual propagation. Large-scale losses of heterozygosity among closely related isolates highlighted one mechanism for rapid genomic changes. Furthermore, allele-balance profiles revealed the common occurrence of heterokaryons. One contemporary U.S. heterokaryotic group could be reconstructed from two genetically distinct sympatric homokaryotic groups, suggesting distinct nuclear genotypes can persist independently or in combination. Together, these findings reveal a multiscale reservoir of extant genetic variation that can persist through population turnover, move among regions, and be reorganized among nuclei and chromosomes, providing the substrate for rapid adaptation to the deployment of host resistance genes.

## Introduction

The oomycete *Bremia lactucae* is the causal agent of lettuce downy mildew, the most destructive foliar disease of lettuce worldwide^1,2^. Disease incidence can reach 100% in sprinkler-irrigated commercial lettuce fields in coastal California, U.S.^3^, and annual crop losses attributable to the disease were estimated at over £15 million in the United Kingdom alone^4^. A combination of chemical control and resistant cultivars is currently used to manage lettuce downy mildew. Over 20 downy mildew resistance (*Dm*) genes have been deployed in lettuce^5^; however, the protection conferred by these genes has been repeatedly compromised by the emergence of resistance-breaking variants of the pathogen^2,6^.

This recurrent breakdown of resistance reflects both the pathogen’s evolutionary potential and the selective pressure it experiences. *B. lactucae* is an obligately biotrophic oomycete with a narrow host range restricted to a few species within the genus *Lactuca*, including cultivated lettuce, *Lactuca sativa*^1,7,8^. *B. lactucae* is heterothallic; it requires coinfection by isolates of opposite mating types, B_1_ and B_2_, for sexual reproduction, which generates novel virulence phenotypes and oospores that enable long-term survival^9,10^. During epidemics, repeated cycles of prolific asexual sporulation can rapidly amplify successful clonal lineages, allowing adapted genotypes to increase in frequency within and across growing seasons. Genetic diversification can also occur during asexual propagation through somatic variation^11^. In other oomycetes, mitotic loss of heterozygosity (LOH) generates extensive chromosomal variation within clonal lineages and is associated with changes in pathogenicity^12,13^. In addition, some *B. lactucae* isolates are heterokaryotic, containing genetically distinct nuclei within individual coenocytic mycelia^14^; changes in the relative abundance of component nuclei can alter virulence phenotypes without sexual recombination^15^. Despite these diverse mechanisms of diversification, it remains poorly understood how genetic variation is generated, maintained, and reorganized to enable repeated adaptation by the pathogen to changing host resistance.

The evolutionary trajectories of *B. lactucae* in Europe and the U.S. may have been shaped by different histories in lettuce cultivation and contemporary agricultural landscapes. *Lactuca serriola*, the wild progenitor of *L. sativa*, is most genetically diverse in Southwest Asia, particularly eastern Turkey and Armenia^16^. The long history of co-evolution between *Lactuca* spp. and *B. lactucae* has been proposed to underlie the extensive variability of their interactions^1,17^. *L. sativa* was domesticated from *L. serriola* in this border region, most likely the Caucasus^18^, and lettuce spread across Europe over thousands of years before its introduction to the Americas in the sixteenth century^19^. In Europe, lettuce is now cultivated across diverse climatic regions and at varying scales, from the Mediterranean to northern Europe, with Spain, Italy and Germany accounting for 74% of European Union (EU) production in 2024^20^. In the U.S., California and Arizona are the main production regions, accounting for more than 90% of the national supply with seasonal shifts in production areas to sustain a continuous supply of lettuce^21^. These differences in the duration and geographic distribution of lettuce cultivation may have impacted opportunities for pathogen dispersal, genetic exchange, and local adaptation.

Breeding for resistance remains the most effective strategy for controlling *B. lactucae*. For more than four decades, virulence profiles of *B. lactucae* isolates have been determined in Europe and the western U.S. to identify effective resistance genes against contemporary *B. lactucae* isolates. This has been achieved by inoculating differential sets of lettuce genotypes carrying different combinations of *Dm* genes^5,22,23^. In 1998, the International Bremia Evaluation Board (IBEB) was established as a joint effort between public and commercial researchers in Europe to standardize virulence phenotyping and coordinate periodic updates to the differential set of resistant lettuce cultivars^24,25^. Of the diverse phenotypes detected through this effort, IBEB has designated as races those isolates that recurred across multiple locations and years and overcame agriculturally important *Dm* genes^25^. In 2013, IBEB was formally expanded to include the western U.S., where virulence phenotyping has been conducted since the 1980s, mainly by the Michelmore laboratory at the University of California, Davis. Although standardized phenotyping protocols have been used, sampling strategies have differed between regions. Isolates recorded in Europe by IBEB-EU have been driven largely by industry interest in emerging resistance-breaking phenotypes, whereas sampling in the western U.S. by IBEB-US has been more opportunistic. Together, these long-term surveillance efforts provide an opportunity to investigate the evolutionary history of this host-pathogen interaction and to understand the processes that generate, maintain, and disseminate resistance-breaking variants of *B. lactucae*.

In this study, we integrated more than four decades of virulence phenotyping data with whole-genome sequencing of *B. lactucae* isolates collected across major lettuce-producing regions worldwide. By combining historical surveillance with population genomics, we examined spatial and temporal patterns of pathogen diversity in relation to resistance deployment, population structure, and intercontinental migration. We further investigated how heterokaryosis and LOH contribute to genetic variation. Together, our findings suggest that the evolution of *B. lactucae* is shaped not only by the generation of new variation but also by the persistence, redistribution, and reorganization of genetic diversity across populations, nuclei, and chromosomes.

## Results

### Four decades of virulence phenotyping capture the diversity of *B. lactucae*

To investigate the long-term evolution of *B. lactucae*, we analyzed virulence phenotype data for 10,536 isolates scored on subsets of 87 lettuce cultivars carrying different resistance genes representing the standardized IBEB differential sets (Table S1). The data generated by IBEB-EU comprised 7,418 European isolates (70%), with France (1,992), the Netherlands (897), and Spain (865) contributing the largest numbers of isolates (Fig. 1A). From the U.S., 3,097 isolates (29%) were collected, most originating from lettuce-producing areas in California and Arizona (Fig. 1B). Sampling spanned from the 1980s to 2025, with a few isolates predating the 1980s and sample numbers increasing substantially in recent decades (Fig. 1C). Together, this temporal and geographic sampling provided an informative resource for investigating how virulence phenotypes have evolved across continents and through time.

**Figure 1.**
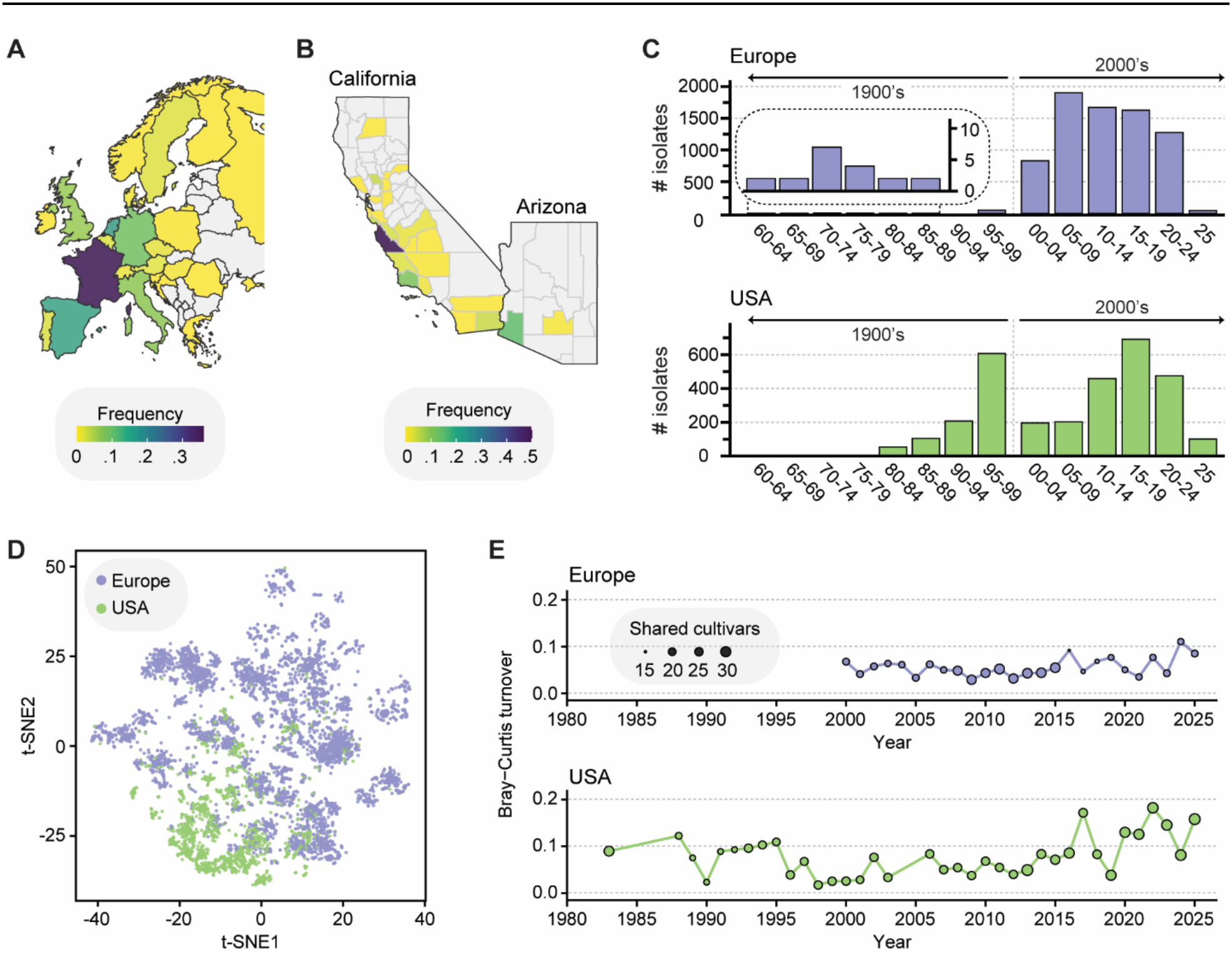
Four decades of virulence phenotypes reveal spatial and temporal differentiation in isolates of *Bremia lactucae*. (**A** and **B**) Geographic distribution of phenotyped isolates across Europe (**A**) and the western U.S. (**B**). (**C**) Temporal distribution of phenotyped isolates. (**D**) Two-dimensional t-distributed stochastic neighbor embedding (t-SNE) projection of virulence phenotypes calculated from pairwise Gower dissimilarities across differential lettuce cultivars. Each point represents one isolate and is colored according to geographic origin. (**E**) Temporal turnover in virulence phenotypes estimated as Bray-Curtis dissimilarity between sampled populations in consecutive years with sample sizes ≥ 20. Higher values indicate greater phenotypic change between adjacent years. Circle size is proportional to the number of shared differential cultivars used to calculate Bray-Curtis dissimilarity.

### European and U.S. *B. lactucae* populations show contrasting patterns of diversity in virulence profiles

To obtain a global view of virulence diversity, we projected virulence phenotypes of isolates into two dimensions using t-distributed stochastic neighbor embedding (t-SNE) (Fig. 1D; Fig. S1). Because the IBEB differential set of lettuce cultivars has been updated multiple times over the past four decades and most historical isolates could not be re-scored against recently added cultivars, the phenotype matrix was sparse: only 234,598 of 916,632 possible isolate-cultivar combinations (25.6%) were scored, with a median of 22 cultivars scored per isolate (Table S1). We therefore computed phenotypic distance using Gower dissimilarity based only on cultivars on which compared isolates were scored together. Despite this sparsity, European and U.S. isolates occupied partially overlapping but distinct regions of phenotypic space (Fig. 1D), indicating possible regional differentiation in virulence composition.

We next tested whether European and U.S. populations differed in overall virulence phenotype composition, using PERMANOVA. The two regional populations occupied significantly different regions of phenotype space (R² = 0.176, P = 0.001). We then quantified regional differences in phenotypic heterogeneity using balanced resampling (250 isolates per region, N = 999). European isolates differed from one another by a mean pairwise Gower dissimilarity of 0.308, compared with 0.278 among U.S. isolates (European dissimilarity exceeded U.S. dissimilarity in 99.4% of replicates), indicating a modest but consistent signal of greater within-population heterogeneity in Europe. This pattern was corroborated by a multivariate dispersion test (PERMDISP; Cohen’s d = 0.234, P = 0.001). Finally, we assessed the richness of virulence phenotypes by clustering isolates on pairwise Gower dissimilarities across a wide range of clustering resolutions (h = 0.005 to 0.200) (Fig. S2). At fine resolution (h < 0.13), U.S. isolates showed a directional tendency toward higher richness than European isolates, though statistical support for this difference was limited. This pattern reversed at coarser resolutions (h ≥ 0.13), where European isolates instead formed a greater number of distinct phenotypic clusters. Although the regional differences may be confounded by ascertainment biases associated with different sampling strategies, the data suggest that European and U.S. isolates differed in virulence composition and exhibited scale-dependent patterns of phenotypic diversity. Overall, European isolates showed modestly greater phenotypic dispersion and formed more distinct phenotype clusters at coarser resolutions, whereas U.S. isolates exhibited a tendency toward greater phenotypic richness at finer resolutions.

### European and U.S. *B. lactucae* populations show contrasting temporal dynamics

We next examined how virulence composition changed over time (Fig. 1E). We quantified temporal turnover as the Bray-Curtis dissimilarity in cultivar-specific virulence frequencies between consecutive sampling years. European populations were typically characterized by relatively low turnover interrupted by occasional large shifts, including a prominent transition between 2023 and 2024 (Fig. 1E). In contrast, U.S. populations exhibited substantially greater temporal variability, with multiple high-turnover transitions occurring throughout the sampling period and becoming particularly pronounced from 2019 onward. Several recent U.S. transitions reached turnover values exceeding those observed during earlier decades, indicating recurrent restructuring of virulence composition rather than a single shift. Together, these results reveal distinct regional modes of virulence evolution, with comparatively episodic change in Europe and more recurrent temporal restructuring in the U.S.

### European and U.S. populations of *B. lactucae* have distinct virulence structures

The 87 lettuce cultivars in the IBEB differential sets carry combinations of known and postulated *Dm* genes. We therefore examined whether virulence reactions across the cultivars occurred independently or were coupled across the sampled *B. lactucae* isolates. We examined cultivar pairs using the phi coefficient (φ) to quantify phenotypic coupling and a state-balance statistic to characterize the composition of each association. The state-balance statistic measures whether both joint phenotype states supporting the observed association were represented—for example, both virulence-virulence and avirulence-avirulence for a positive association—or the association was driven primarily by one state. Among cultivar pairs sharing an identical resistance gene, phenotypic coupling was generally strong (median ϕ ≈ 0.69 across 17 regional pairs with at least 200 shared isolates), although the balance between the joint phenotype states supporting these associations varied substantially (Table S2).

Next, we examined the broader structure of correlated virulence phenotypes across the differential set. Cultivar pairs with ∣ϕ∣ ≥ 0.3, state balance ≥ 0.4, and at least 200 shared isolates were retained to construct regional virulence-association networks (Fig. 2A). The European and U.S. networks differed in their organization, with correlated virulence responses frequently observed across different cultivars. Notably, although six cultivars were represented in both regional networks, no identical cultivar-pair association was retained in both regions, indicating that the structure of correlated virulence phenotypes was strongly region-specific. The European network contained 14 cultivars connected by 17 associations and had moderate community structure (Q = 0.431), whereas the U.S. network contained 22 cultivars and 24 associations and was substantially more modular (Q = 0.682). Relative to randomized networks, European modularity was only modestly elevated (Z = 1.31), whereas U.S. modularity was higher than expected (Z = 4.12). Therefore, U.S. virulence phenotypes were organized into relatively discrete groups of correlated virulence patterns, whereas European isolates formed a less sharply partitioned association structure. This contrast was robust across state-balance thresholds from 0 to 0.55, with U.S. networks consistently showing greater excess modularity than European networks.

**Figure 2.**
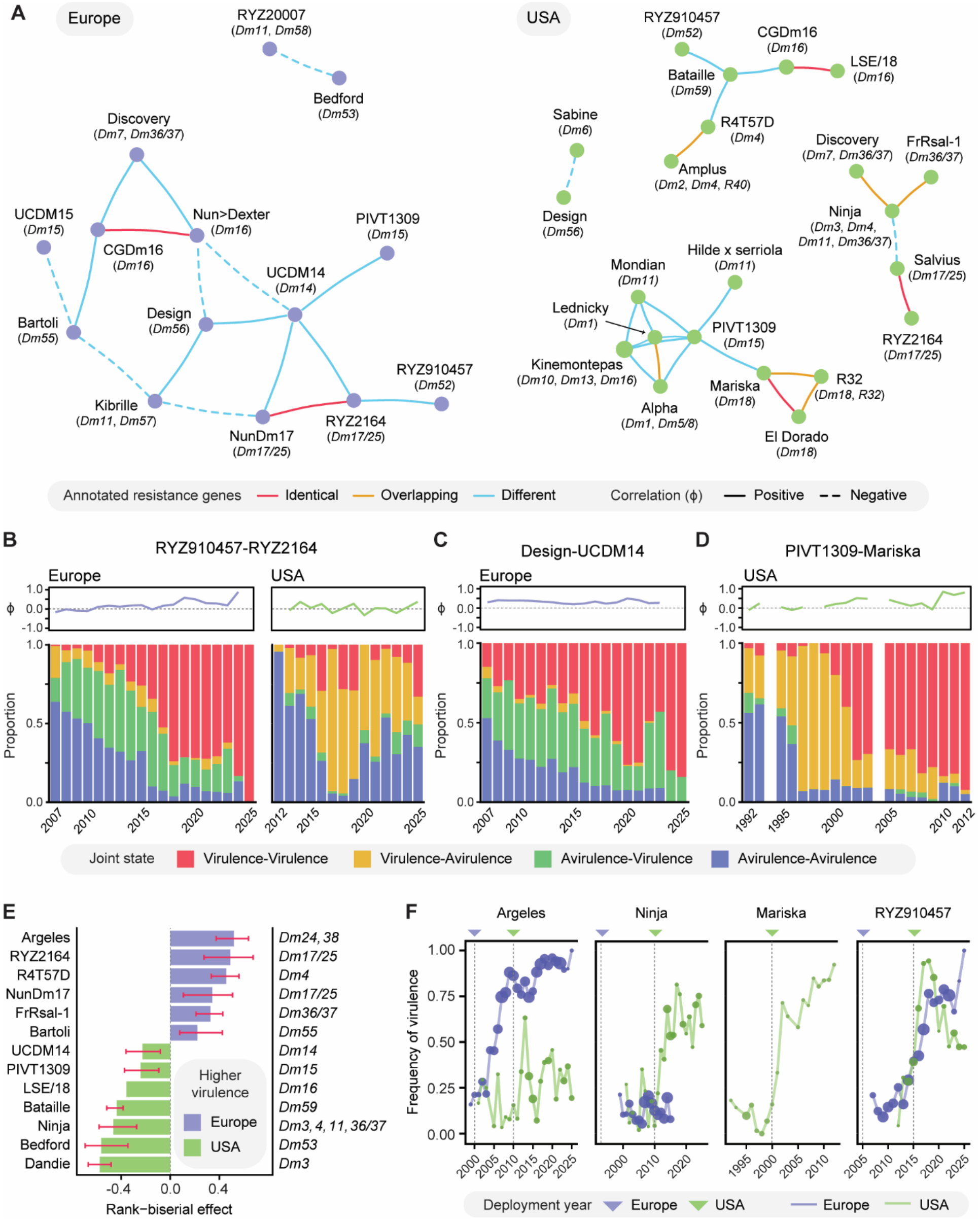
Virulence structures of *Bremia lactucae* are regionally distinct and shaped by temporally dynamic cultivar associations and resistance gene deployment. (**A**) Virulence-association networks for European and U.S. isolates. Cultivar pairs are retained if at least 200 shared isolates were scored on both cultivars, with ∣ϕ∣ ≥ 0.3 and state balance ≥ 0.4. Nodes represent differential cultivars, edge color denotes the relationship between resistance-gene annotations of the connected cultivars, and line type indicates the direction of the association. (**B-D**) Temporal decomposition of selected cultivar-pair associations. The upper panels show yearly ϕ values, and the lower panels show the annual composition of the four joint phenotype states among isolates scored for both cultivars: virulence-virulence, virulence-avirulence, avirulence-virulence, and avirulence-avirulence. € Cultivar-specific Europe-U.S. virulence contrasts quantified using rank-biserial effect sizes. Positive values indicate higher virulence scores in Europe, and negative values indicate higher virulence scores in the U.S. Error bars show 95% year-block bootstrap confidence intervals (N = 4,999). (**F**) Temporal trajectories of virulence frequency for cv. Argeles, Ninja, Mariska and RYZ910457 with documented regional resistance deployment histories. Points show virulence frequency within collection years, with point size proportional to the number of scored isolates. Triangles denote approximate regional deployment timing based on historical records. European isolates were not phenotyped on Mariska.

### Regional virulence networks reflect population structure rather than fixed trait associations

To determine whether these co-virulence associations were stable through time, we decomposed selected network edges by collection year. Strong associations across the full historical dataset frequently resulted from temporal shifts in the frequencies of different virulence phenotypes rather than from stable coupling between responses to individual cultivars. For example, (a)virulence associations on RYZ910457-RYZ2164 showed markedly different trajectories between regions: European populations transitioned from predominantly co-avirulent or discordant phenotypes in the late 2000s to the dominance of co-virulence after the mid-2010s, whereas U.S. populations fluctuated among multiple joint states over the same period without a comparable directional shift in ϕ (Fig. 2B). Temporal restructuring was likewise evident for (a)virulence associations on Design-UCDM14 in Europe, where co-virulence progressively increased as co-avirulence declined (Fig. 2C), and for (a)virulence associations on PIVT1309-Mariska in the U.S., where co-avirulent and discordant states were progressively replaced until co-virulence dominated the population (Fig. 2D). Together, these patterns indicated that strong historically pooled associations can arise through changes in population composition and lineage turnover rather than requiring temporally invariant coupling between virulence traits. Accordingly, we interpreted the regional networks as summaries of population-level virulence structure and its regional differentiation, rather than as evidence of fixed linkage among virulence traits.

### Regional differences in virulence reflect resistance-gene deployment histories

We next examined which differential cultivars contributed most strongly to the phenotypic differences between Europe and the U.S. Rank-biserial effect sizes revealed pronounced virulence-specific contrasts, with virulence substantially higher on several differential cultivars in Europe and on others in the U.S. (Fig. 2E). Differential cultivars on which isolates displayed higher virulence in either region carried diverse *Dm* genes, supporting the conclusion that regional differentiation reflects distinct combinations of virulence phenotypes.

Historical records of regional deployment were available for several *Dm* genes carried by cultivars on which either European or U.S. isolates showed pronounced regional differences in virulence (Fig. 2E; Table S3). We examined whether contrasting virulence trajectories corresponded to the timing of *Dm* gene deployment. Ninja (*Dm3*, *Dm4*, *Dm11,* and *Dm36/37*) and Argeles (*Dm24*/*38*) were deployed extensively in Europe beginning in the 1990s and 2000s, respectively, and were introduced into U.S. production during the 2010s. Virulence frequencies increased following widespread deployment of Ninja in the U.S. and Argeles in Europe (Fig. 2F). This pattern extended beyond cultivars that contributed strongly to the overall Europe-U.S. differences. For example, *Dm18* was deployed in Europe in the 1980s and in the U.S. in the early 2000s. By the time Colorado (*Dm18*) was first included in the European records in 1999, a large proportion of tested isolates was already virulent. In contrast, earlier and denser phenotyping of U.S. isolates on Mariska (*Dm18*) captured the increase in virulence at a high temporal resolution in relation to resistance-gene deployment (Fig. 2F). In the case of RYZ910457 (*Dm52*), virulence increased at about the same time in Europe and the U.S. despite an approximately ten-year difference in resistance-gene deployment (Fig. 2F). This difference may reflect less intense deployment of *Dm52* in Europe than that of other *Dm* genes, such as *Dm24*/*38* present in Argeles (Table S3). Together, these temporal patterns indicate that the widespread deployment of *Dm* genes was often followed by rapid increases in the frequency of corresponding virulence, consistent with the relatively short-lived efficacy of individual *Dm*-gene resistance under sustained field deployment.

### Temporal change, more than geographic origin, structures virulence phenotypes within the U.S.

To understand the evolution of *B. lactucae* within a continent, we focused on U.S. isolates originating from California and Arizona, where the majority of lettuce production occurs (Fig. 1B). A Mantel test relating pairwise geographic distance to pairwise Gower dissimilarity among isolates detected a statistically significant but weak positive association between geographic and virulence-phenotype distances (r = 0.060, P = 0.001). Although California and Arizona are geographic neighbors, the climate varies considerably among their production areas. Monterey County and other coastal counties in California have a cool climate for late spring and summer production; Imperial County, California, and Yuma County, Arizona have desert climates suitable for winter production. The San Joaquin Valley is a minor production area that has an intermediate climate for early spring and fall production. We therefore classified counties into Central Coast (N = 1,974), Desert (N = 529), and San Joaquin Valley (N = 65), excluding all other areas (N = 155) (Table S1). Among isolates with sufficient data coverage, phenotypic differentiation between Central Coast and Desert was small but statistically significant (R² = 0.032, P = 0.001) and was substantially attenuated after accounting for collection year (region: R² = 0.008, P = 0.001; time: R² = 0.288, P = 0.001). Together, these analyses reveal a small geographic component to U.S. virulence structure across multiple spatial scales, while demonstrating that much of the apparent geographic differentiation is associated with temporal changes in the population.

### Monterey County reveals recurrent, phenotypically distinct expansions of the B₁ mating type

In lettuce production fields, the B₁ mating type occurs much less frequently than B₂, although the biological basis of this imbalance remains unclear. Over the past four decades, we have determined the mating type of 2,263 isolates of *B. lactucae* collected in the U.S. (Table S1). These data revealed marked spatial and temporal variation, with an overall B₁ frequency of 8.6% across the four decades (Fig. S3). Mating-type records were sparse and discontinuous across most counties, but Monterey County provided the most continuous longitudinal record (Fig. 3A; Fig. S4). In Monterey, the frequency of B₁ isolates increased during two recent intervals, 2014-2019 and 2023-2025, both of which coincide with periods of elevated turnover of virulence phenotypes within the county (Fig. 3B).

**Figure 3.**
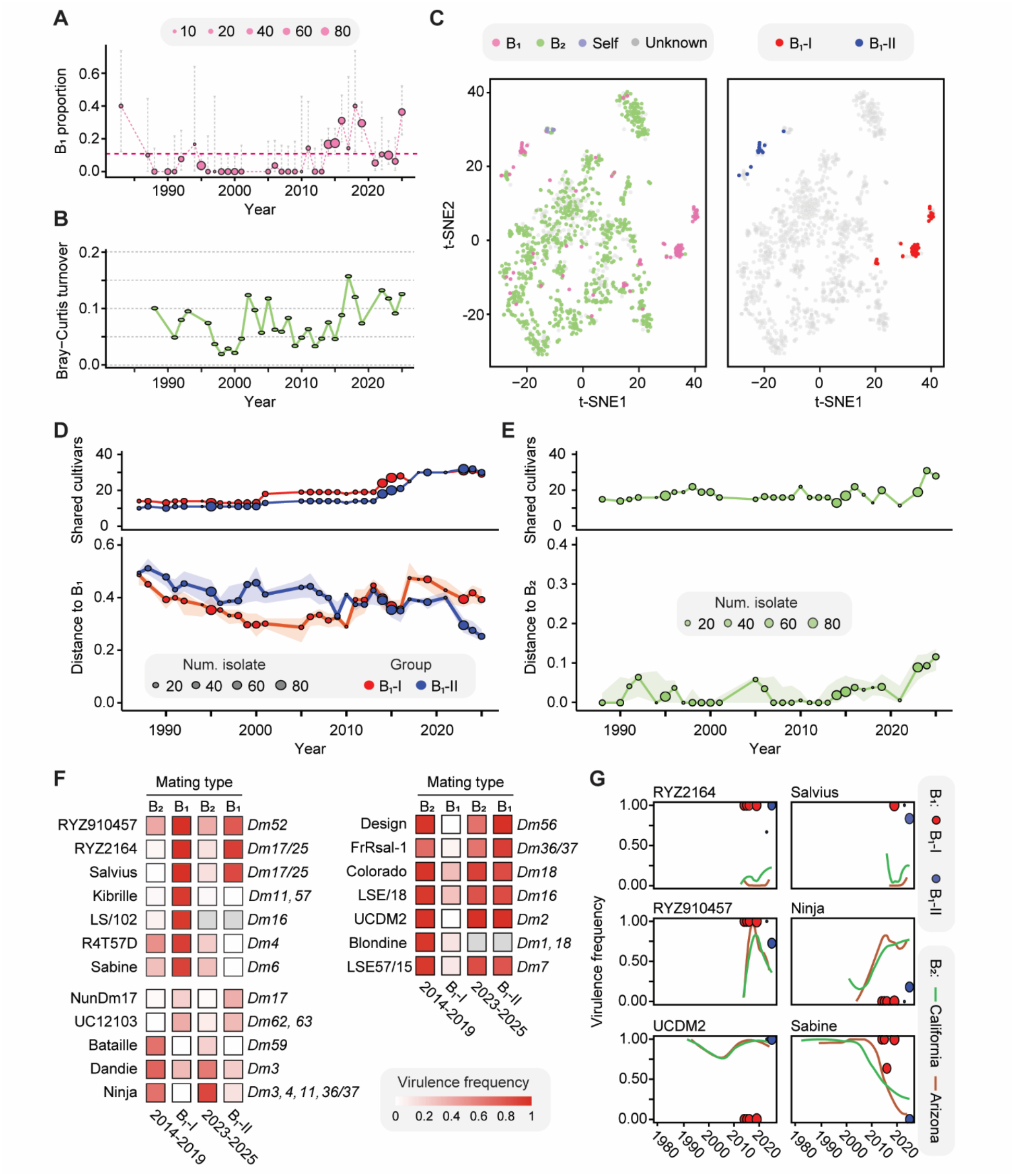
Recurrent expansion of distinct B₁-associated virulence groups accompanied temporal turnover in California populations. (**A**) Temporal dynamics of the B₁ mating type in Monterey County, California. The annual proportion of B₁ among isolates classified as B₁ or B₂ is shown; point size represents the number of isolates sampled, vertical dotted lines show 95% binomial confidence intervals, and the horizontal dashed line indicates the overall B₁ frequency. (**B**) Temporal virulence turnover in Monterey County, quantified using Bray-Curtis dissimilarity in virulence frequencies between consecutive sampling years. (**C**) t-SNE projection of virulence phenotypes for isolates collected from Monterey County. Isolates are colored by mating type (left) or membership in two B₁-associated virulence groups (right). Unassigned isolates are shown in gray. (**D**) Temporal similarity of B₂ populations to B₁-I or B₁-II in Monterey County. The top panel indicates the number of shared differential cultivars on which compared B₁ and B₂ populations were scored. The bottom panel displays the mean Gower distance of isolates sampled in each year to the centroid of B₁-I or B₁-II. (**E**) Temporal phenotypic novelty within B₂ populations. The top panel indicates the number of shared differential cultivars shared on which compared B₂ isolates were scored. The bottom panel displays the distance of each B₂ isolate to its nearest previously observed B₂ phenotype. (**F**) Virulence frequencies of B₁-I, B₁-II, and contemporaneous B₂ isolates on differential cultivars. (**G**) Temporal trajectories of virulence frequency on differential cultivars. Curves show trajectories for B₂ populations in each state; points show virulence frequencies in B₁-I and B₁-II, with point size proportional to the number of isolates tested.

To determine whether these increases reflected expansion of the same B₁ phenotypes, we identified the dominant B₁ virulence phenotype associated with each increase and used phenotypic similarity to recover matching B₁ isolates across the Monterey collection. The first increase (B₁-I) was dominated by a group of 51 closely related B₁ isolates sampled between 2014 and 2019. Notably, 42 isolates came from romaine lettuce, of which 24 were collected from cv. Salvius likely introduced in the early 2010s to California (Table S1)^26^. The later increase (B₁-II) was associated with a distinct group of 16 isolates sampled between 2023 and 2025 (Fig. 3A). Other B₁ phenotypes were also present during both intervals, indicating that phenotypically distinct populations coexisted. Projection of virulence profiles by t-SNE placed B₁-I and B₁-II in distinct regions of phenotypic space (Fig. 3C). This separation was also evident from pairwise phenotype distances: mean within-group Gower distances were 0.170 for B₁-I and 0.192 for B₁-II, compared with 0.399 between the two groups. PERMANOVA confirmed strong phenotypic differentiation between B₁-I and B₁-II (R² = 0.538, P < 0.001), with no evidence that the separation was driven by unequal within-group dispersion (PERMDISP, P = 0.606). Therefore, the two recent increases in B₁ frequency were associated with expansions of phenotypically distinct lineages rather than repeated expansion of the same B₁ phenotype.

### B₁ expansions show distinct relationships to contemporaneous B₂ phenotypes

We next examined how the two B₁-associated virulence backgrounds related phenotypically to the more abundant B₂ population. For each B₂ isolate, we calculated its phenotypic distances to the centroid of B₁-I and B₁-II using pairwise Gower distances based on data from shared differential cultivars (Fig. 3D). During the emergence and expansion of each B₁ group, B₂ isolates remained relatively dissimilar to B₁-I, whereas they became increasingly similar to B₁-II over time. We then traced broader phenotypic changes within the B₂ population by quantifying the novelty of each B₂ isolate as its distance to the nearest B₂ phenotype observed in an earlier sampling period (Fig. 3E). B₂ populations generally showed low nearest-prior distances throughout much of the historical record, indicating repeated recovery of similar virulence profiles. However, phenotypic novelty increased modestly in more recent periods, particularly after 2015, and was highest during 2020-2025. We examined whether these trends could reflect technical artifacts arising from temporal increases in the number of shared differential cultivars scored across isolates. Both patterns were retained when analyses were restricted to a conserved core set of cultivars, supporting that they were not driven by changing phenotype coverage. Together, these analyses distinguish two patterns of B₁ emergence. The first B₁ expansion involved isolates with virulence profiles distinct from those of the contemporaneous B₂ population. In contrast, the second B₁ expansion involved isolates with virulence profiles increasingly similar to those of B₂ isolates, even as phenotypic novelty within the B₂ population increased.

### Cultivar-specific virulence trajectories reveal shared and distinct responses in B₁ and B₂ populations

We next identified the differential cultivars that contributed to the separation of B₁-I, B₁-II, and B₂ isolates during the corresponding sampling periods. The two B₁ groups differed in specific combinations of virulence and avirulence (Fig. 3F). B₁-I was frequently virulent on RYZ910457 (*Dm52*), RYZ2164 (*Dm17/25*), Kibrille (*Dm11, Dm57*), R4T57D (*Dm4*), and Sabine (*Dm6*), while remaining avirulent on cultivars to which contemporaneous B₂ isolates were virulent, including Design (*Dm56*) and UCDM2 (*Dm2*). B₁-II retained some of these traits but differed from B₁-I on cultivars carrying other resistance genes and more closely resembled recent B₂ populations across multiple cultivars (Fig. 3F). This pattern indicated shared virulence states between B₁-II and B₂.

Examination of temporal changes in virulence frequencies on individual cultivars suggested a contribution of host-associated selection (Fig. 3G). B₁-I isolates were virulent on romaine lettuce cv. Salvius (*Dm25*) raising the possibility that deployment of this cultivar in the early 2010s favored their virulence phenotype. B₁-I was similarly virulent on RYZ910457 (*Dm52*), which was deployed in the U.S. in 2015, around the time B₁-I was first detected (Table S3). Notably, virulence on RYZ910457 subsequently increased among B₂ isolates in both California and Arizona, rising from a low frequency around 2014 to high frequency by the end of the decade (Fig. 3G). The presence of this phenotype in B₁-I at its initial detection, followed by its parallel increase in B₂ populations, supports selection favoring virulence on *Dm52* across both mating types. Virulence on other cultivars exhibited contrasting trajectories between the two B₁ groups and among B₂ populations, indicating that these changes were cultivar-specific rather than a generalized increase in virulence (Fig. 3G).

Together, these observations suggest multiple, non-exclusive processes underlying the two B₁ expansions. Mating type is likely genetically independent of virulence; therefore, the increase in the B_1_ mating type is coincidental to the selection of isolates carrying advantageous virulence phenotypes. B₁-I may have expanded from a pre-existing or introduced isolate carrying virulence to recently deployed cultivars, while similar host-associated selection independently increased some of the same virulence traits in B₂ populations. The expansion of B₁ isolates may have increased opportunities for sexual reproduction with B_2_ isolates; the later similarity of B₁-II to contemporaneous B₂ isolates is compatible with recombination followed by selection. However, virulence phenotype data alone cannot determine whether B₁-I contributed genetically to these later populations or whether their shared virulence phenotypes arose independently under similar selection pressures. Nevertheless, these results show that temporally coordinated, cultivar-specific changes reshaped virulence phenotypes of isolates with both mating types and accompanied recurrent increases in the frequency of B₁ isolates.

### Mitochondrial SNPs reveal distinct lineages of global *B*. *lactucae*

To investigate genotypic relationships among isolates of *B. lactucae*, we sequenced the genomes of 202 isolates and independently generated three sequencing datasets for SF5 as controls. The collection spanned nearly 60 years and was enriched for isolates from Europe (66 isolates) and the U.S. (106 isolates) (Fig. 4A, B; Table S4). Isolates from South America, Asia, and Australasia were also included to examine broader genetic relationships.

**Figure 4.**
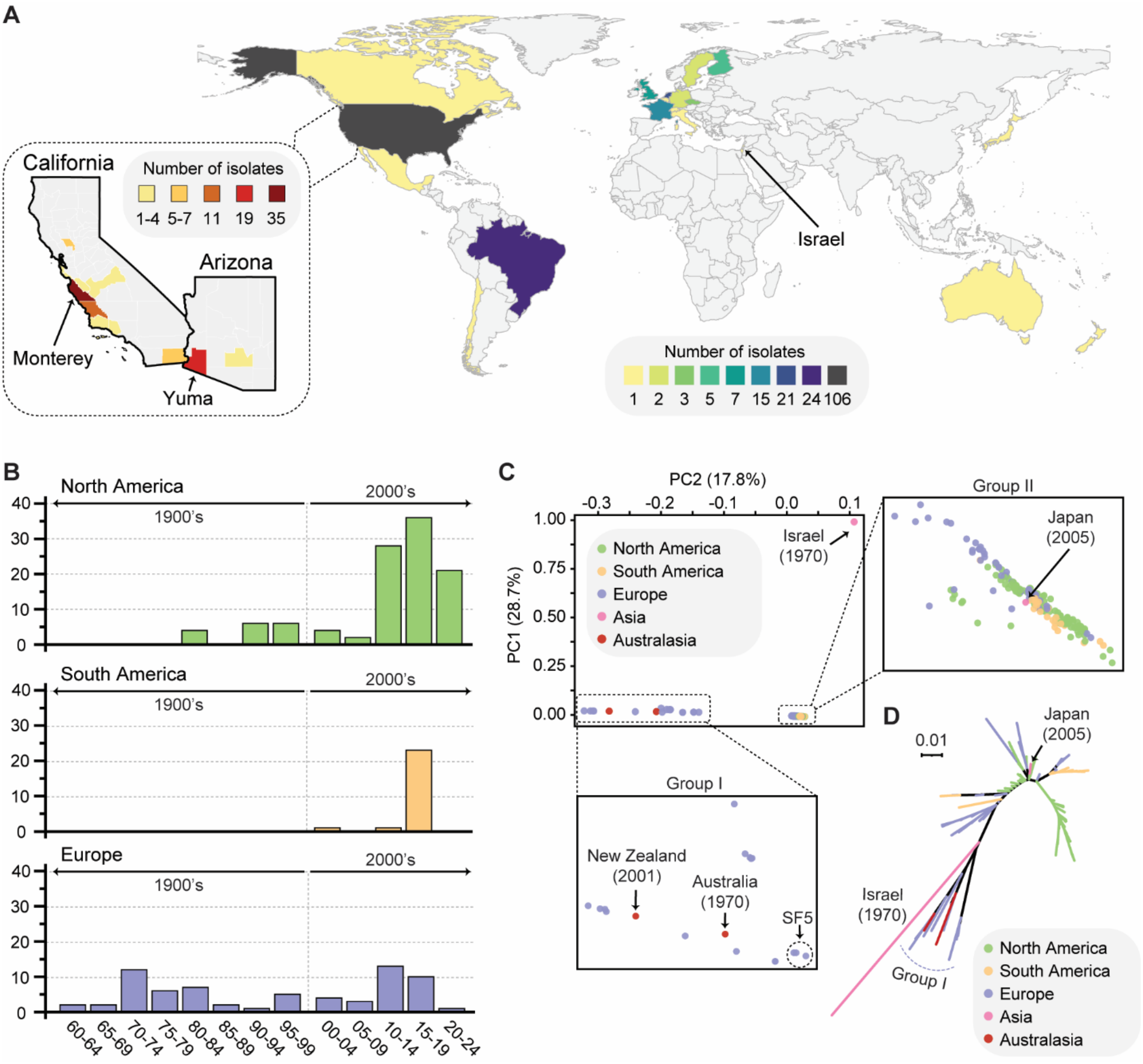
Global historical sampling reveals mitochondrial lineages of *Bremia lactucae*. (**A**) Geographic distribution of sequenced *B. lactucae* isolates. The inset shows county-level sampling in California and Arizona. (**B**) Temporal distribution of isolates by geographic region. (**C**) Principal component analysis (PCA) of mitochondrial SNPs. Isolates are colored by geographic origin. (**D**) Unrooted phylogeny of sequenced isolates inferred from mitochondrial SNPs. Branch colors indicate geographic origin.

We first assessed genetic variation across the mitochondrial genomes: only 346 of 42,756 sites displayed low to moderate frequencies of single nucleotide polymorphisms (SNPs) (Fig. S5). Mitochondrial DNA is uniparentally inherited in *B. lactucae*, and this low number of informative sites limits the resolution with which lineage relationships can be inferred. Despite this limitation, principal component analysis (PCA) based on mitochondrial sequence identified IL4, collected from Israel in 1970, as an outlier, while the remaining isolates separated into two major groups (Fig. 4C). Group I consisted primarily of European isolates collected from 1970 to 2015, together with two isolates from Australia and New Zealand (Fig. 4C). Group II composed tightly clustered isolates from Europe, the Americas, and Japan.

Although phylogenetic inference was likewise limited, the tree generated using mitochondrial SNPs was consistent with the PCA: IL4 had the longest branch, and Group I formed an exclusive clade (Fig. 4D). Together, these data reveal three mitochondrial groupings among the sequenced isolates: a divergent haplotype represented by IL4, a Group I lineage enriched for older European and Australasian isolates, and a broadly distributed, Group II lineage composed of closely related isolates from multiple lettuce-producing continents.

### Nuclear population structure only partially corresponds to mitochondrial lineages

To resolve nuclear population structure, we analyzed 158 *B. lacunae* isolates and three SF5 controls that had sufficient sequencing depth and genome coverage breadth for population-genetic analysis (Fig. S6). Nuclear SNPs were filtered based on quality for NeighborNet analysis and further pruned for linkage disequilibrium (LD), leaving approximately 1.09 million SNPs for nuclear PCA (Fig. 5). The three SF5 controls clustered tightly in both analyses, supporting the reproducibility of our dataset (Fig. 5).

**Figure 5.**
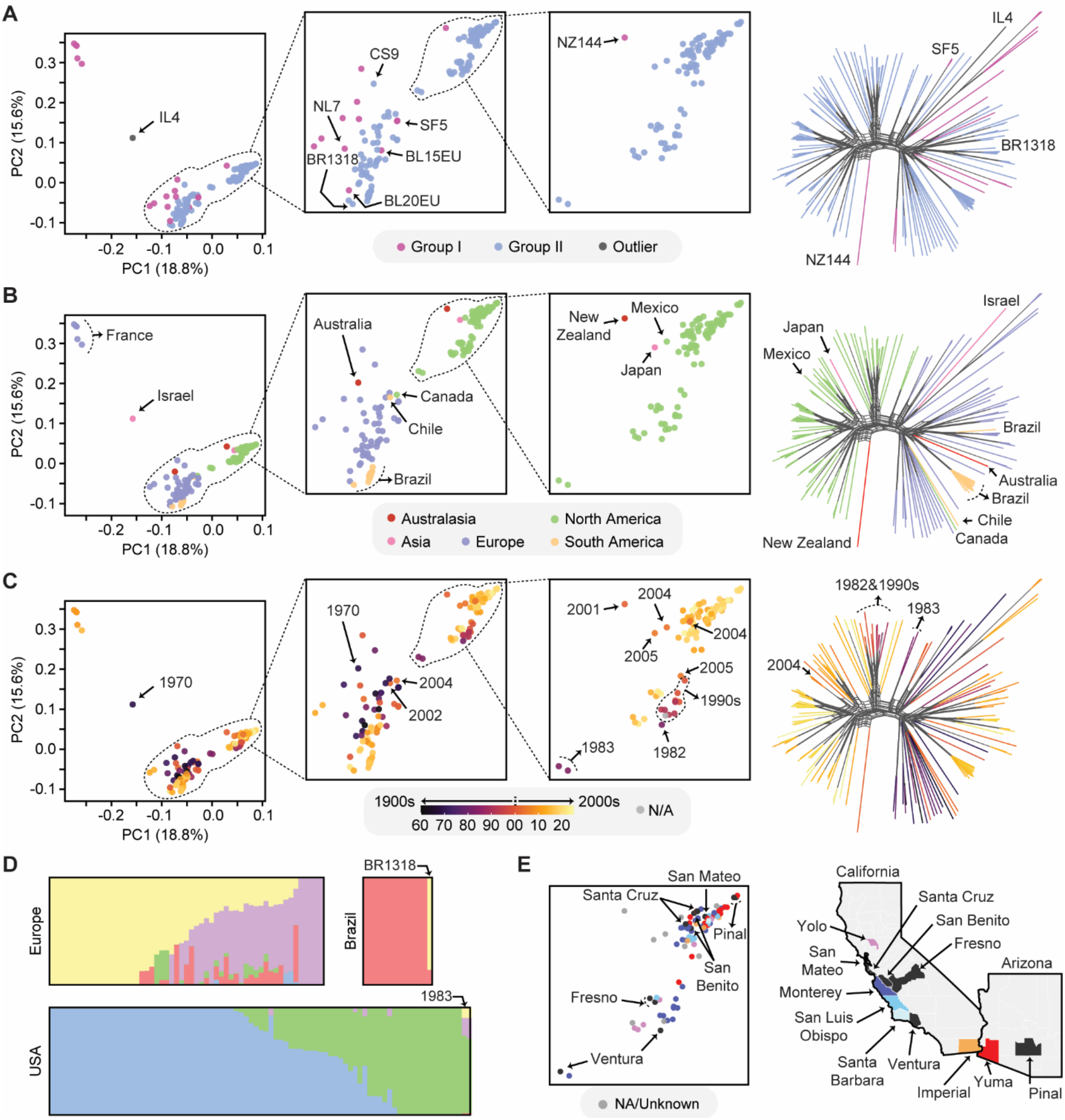
Nuclear population structure reveals global migration, temporal turnover, and incomplete correspondence with mitochondrial lineages. (**A-C**) Principal component analysis (PCA) and NeighborNet analysis of nuclear SNPs. Each point represents one isolate. In each PCA panel, the left plot displays all samples, the middle inset excludes outliers, and the right inset focuses on U.S. isolates. Isolates are colored according to (**A**) mitochondrial lineage assignment, (**B**) geographic origin, and (**C**) collection year. (**D**) Admixture proportions at K = 5, with isolates grouped by geographic region. Each vertical bar represents one isolate, and colors indicate inferred ancestry components. (**E**) PCA inset of U.S. isolates colored according to county of collection. The accompanying map shows county-level sampling locations.

Nuclear population structure revealed two deeply divergent lineages (Fig. 5A). IL4 from Israel was exceptional in both the nuclear PCA and NeighborNet analyses, occupying a divergent position relative to all other isolates. French isolates collected from either wild *L. serriola* or cv. Kigalie formed a separate nuclear lineage in the upper-left region of the PCA plot, suggesting that they lie outside the main cultivated-lettuce-associated population. In contrast, mitochondrial Group I and Group II isolates showed only partial separation in nuclear space (Fig. 5A). Some European Group I isolates, such as BL15EU and SF5, clustered near or within the Group II-dominated nuclear PCA space. Together, these results underscore that mitochondrial lineages capture only part of the population history of *B. lactucae*, while nuclear SNPs reveal additional structure, including divergent lineages, wild-host-associated diversity, and incomplete correspondence between mitochondrial and nuclear ancestry.

### Global population structure of *B. lactucae* supports several European-associated migration events

We then examined potential migration events (Fig. 5B; Table S4). European and U.S. isolates occupied distinct regions of nuclear PCA space with substantial geographic structure. However, isolates from other continents did not form a single global lineage. Instead, those collected from Australia in 1970, Chile in 2002, Canada in 2004, and Brazil between 2013 and 2017 clustered near European isolates, while occupying distinct positions within this broader nuclear diversity (Fig. 5B). Consistently, we found that these isolates shared more genetic drift, as defined by outgroup f_3_ statistics, with European lineages than with the U.S. lineages, supporting European-associated origins. We then used pairwise cladality tests to examine whether the Europe-associated isolates were statistically interchangeable with one another with respect to the outgroup populations. These analyses indicated that Chilean and Canadian isolates formed one distinguishable group and the Brazilian isolate BZ1318 (2013) represented a second one that was distinct from both Europe and later Brazilian isolates. The Australian isolate and the later Brazilian isolates could not be statistically distinguished from pooled European diversity, which may reflect either high retention of an ancestral European-like genetic variation or insufficient time for divergence following migration. Together, these results support at least two independently distinguishable Europe-associated migrations of *B. lactucae* into Canada and Latin America.

We conducted admixture analysis to examine nuclear ancestry patterns among globally distributed isolates. Because cross-validation errors were broadly similar across K values, we interpreted admixture components as descriptive summaries of ancestry rather than evidence for a single definitive number of ancestral populations (Fig. S7). At K = 5, which yielded the lowest cross-validation error, European isolates collectively contained all five ancestry components, indicating that Europe-associated populations represent the broad diversity sampled in this study (Fig. 5D). In contrast, U.S. and Brazilian isolates were each dominated by more restricted subsets of these ancestry components. This pattern was corroborated by direct comparisons of nuclear sequence diversity. European isolates showed higher expected heterozygosity (0.174 vs 0.155), greater rarefied allelic richness (1.78 vs 1.59), and greater rarefied private allelic richness (1.46 million vs 0.43 million) than U.S. isolates. Together, these patterns support that U.S. populations represent a genetically differentiated subset of the broader diversity present in Europe, consistent with population bottlenecks following one or more migrations. More broadly, the data support repeated intercontinental movement of *B. lactucae* from the more diverse European population while not excluding contributions from unsampled populations or more complex migration histories.

### U.S.-associated *B. lactucae* lineages are connected to globally sampled isolates

Dissemination patterns were also observed around the U.S. isolate cluster (Fig. 5B). A Mexican isolate collected in 2004 and a Japanese isolate collected in 2005 were positioned near the U.S. cluster, suggesting migration of closely related lineages within or between continents. Notably, a New Zealand isolate assigned to mitochondrial Group I clustered closely with U.S. isolates in both nuclear PCA and NeighborNet analyses (Figs. 4C and 5B). This mitochondrial-nuclear discordance may reflect past genetic exchange between divergent lineages, potentially involving a Europe-associated mitochondrial background and a U.S.-associated nuclear background. Outgroup f_3_ statistics confirmed that the Mexican, Japanese, and New Zealand isolates each shared more drift with the U.S.-associated lineage than with Europe, supporting their placement as U.S.-associated. Pairwise cladality tests indicated that the Mexican and New Zealand isolates were each significantly distinguishable from the U.S.-associated lineage and from one another. Therefore, the U.S.-associated *B. lactucae* lineages, like the European lineages, were connected to globally sampled isolates through multiple relationships, consistent with migration among continents.

### North American *B. lactucae* populations show temporal turnover and regional persistence

We surveyed temporal changes among isolates of *B. lactucae*, particularly within the U.S. (Fig. 5C). Older U.S. isolates sampled in 1982 and 1983 occupied positions outside the modern cluster with substantial temporal turnover in genomic composition. The two isolates from 1983 (C83M40 and C83M42) were especially divergent in both PCA and NeighborNet analyses, with no closely related modern isolates sampled in this study. We therefore examined whether this temporal differentiation reflected loss of historical allelic variation or persistence of the same gene pool in new genomic combinations. Nearly all informative alleles present in C83M40 and C83M42 were retained in modern populations, indicating that their distinct placement largely reflects changes in multilocus genomic composition, possibly due to sexual recombination, rather than loss of the underlying genetic diversity in modern lineages.

A second lineage, consisting primarily of Monterey isolates collected in 1982 and the 1990s and a Yuma isolate collected in 2005, was more closely related to the prevalent modern lineage but remained genetically distinct (Fig. 5C). Nevertheless, approximately 98% of informative alleles present in this second historical lineage were retained in the modern U.S. population, suggesting that genetic variation persisted despite turnover in multilocus genotypes. Notably, these historical isolates clustered with more recent isolates from Yolo County collected between 2016 and 2023 and a Fresno County isolate collected in 2014 (Fig. 5C). Comparison of the second historical lineage and its more recent relatives revealed temporal continuity outside the dominant modern population: 96.1% of informative alleles present in the early isolates were retained among the recent isolates, supporting persistence and diversification of this historical gene pool. Collectively, these patterns are consistent with the historical gene pool represented by the second lineage contributing to both the dominant modern U.S. population and the recent isolates from Yolo and Fresno counties.

Finally, many modern isolates from major lettuce production regions, particularly Monterey and Yuma, formed tight clusters, suggesting recent expansion of closely related genotypes (Fig. 5E). This dominant lineage was also associated with intercontinental movement, suggesting that closely related genotypes occur beyond the U.S. Together, these results indicate partial population turnover in western U.S.: some older lineages appear to have declined or disappeared from current sampling, whereas others persist alongside modern lineages with broader geographic distributions.

### *B. lactucae* isolates display extensive karyotic variation

Due to heterokaryosis, an isolate of *B. lactucae* can contain genetically distinct nuclei within individual coenocytic mycelia^14^, and nuclear SNP genotypes may not fully capture the genetic composition of an isolate. To examine karyotic diversity, we characterized allele-balance distributions at heterozygous SNP sites for each isolate and summarized genome-wide patterns using PCA (Fig. 6A). Unsupervised k-means clustering (K = 2) classified 75 and 84 isolates into homokaryotic and heterokaryotic groups, respectively (Table S4). Six of these isolates were considered ambiguous due to discordance relative to VCFvariance, which uses the variance of allele-balance distributions for karyon classification^27^. This PCA-based classification was largely captured by the first principal component, which accounted for 69.4% of the total variance (Fig. 6A). Both homokaryotic and heterokaryotic isolates were present in Europe and the U.S., indicating that karyotic variation is a widespread feature of *B. lactucae* populations (Fig. S8).

**Figure 6.**
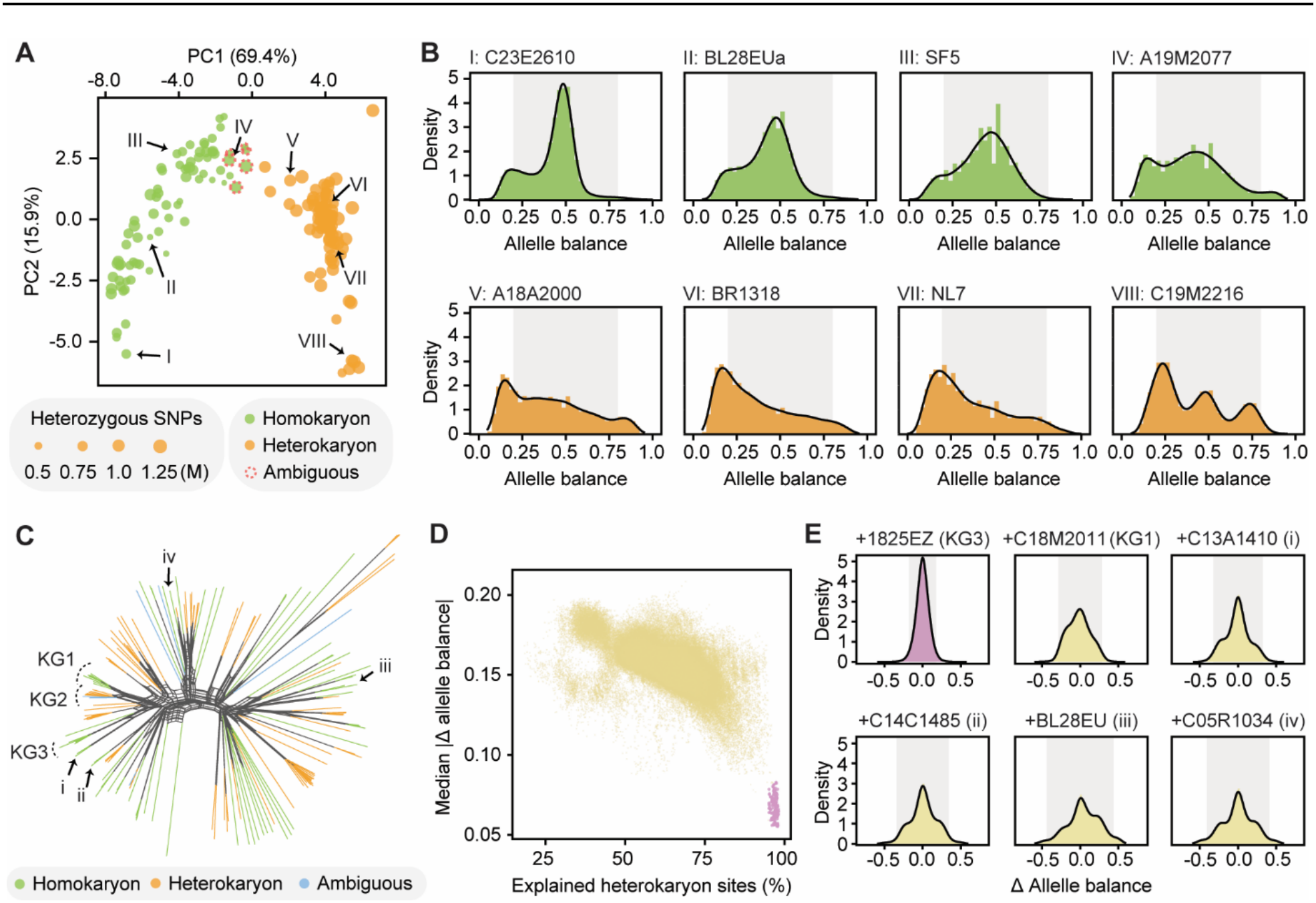
Extensive karyotic diversity and heterokaryon composition among isolates of *Bremia lactucae*. (**A)** Principal component analysis (PCA) of allele-balance profiles at heterozygous SNP sites in 161 isolates. Each point represents one isolate with point size proportional to the number of heterozygous SNPs. Isolates were classified as homokaryons or heterokaryons using unsupervised clustering with K = 2. Isolates with classifications discordant with those obtained from VCFvariance are labeled as ambiguous and indicated with red dotted circles. (**B**) Representative allele-balance density distributions for eight isolates shown in panel A. Gray shading denotes the allele-balance interval of 0.2 to 0.8 used for PCA. (**C**) NeighborNet graph colored according to karyotic classification, with three karyotic groups labeled KG1-KG3 and four isolates labeled i-iv. (**D**) Reconstruction of heterokaryon allele balance using pairs of homokaryons. For each heterokaryon, 100,000 randomly sampled heterozygous sites were compared against every pair of homokaryons. The fraction of heterozygous sites explained by each candidate homokaryon pair and the median absolute allele-balance difference between the observed and reconstructed heterokaryon profiles are shown. Each point represents a comparison between one heterokaryon and one pair of homokaryons. (**E**) Representative distributions of allele-balance residuals (Δ allele balance) between the observed profile of heterokaryon A20M2242 from KG2 and profiles reconstructed by pairing A19M2230 from KG1 with one of four homokaryons from KG3, KG1, i, ii, iii and iv in panel C. Gray shading highlights the interval containing 95% of observations.

The separation between homokaryotic and heterokaryotic states was not discrete (Fig. 6A). Instead, genome-wide allele-balance profiles varied continuously (Fig. 6B). For example, C23E2610 (Fig. 6A; I) was representative of a homokaryon, with a strong allele-balance peak near 0.5 as expected for a mycelium harboring a single nuclear genotype. In contrast, C19M2216 (Fig. 6A; VIII) showed three distinct peaks at allele balances of approximately 0.25, 0.50, and 0.75, a pattern consistent with a mixture of alleles from two divergent nuclei (four haplotypes) contributing in approximately equal proportions. However, BL28EUa to NL7 (Fig.6A; II to VII) displayed progressively broader central peaks and increasingly prominent shoulders, indicative of more heterogeneous allele contributions from multiple nuclei in different proportions. Therefore, genome-wide allele-balance profiles in *B. lactucae* form a continuum reflecting varying degrees of karyotic complexity, with heterokaryons potentially harboring two or more distinct nuclear genotypes in unequal proportions.

Despite variation in allele-balance distributions within each predicted karyotic state, NeighborNet analysis often resolved clusters enriched for either inferred homokaryons or heterokaryons (Fig. 6C). Because NeighborNet relationships rely on genome-wide SNP distances, we cannot exclude the possibility that the apparent clustering of heterokaryons is partially influenced by the complex allele compositions of heterokaryotic genomes themselves. Nevertheless, the NeighborNet network with distinct clusters composed predominantly of homokaryons or heterokaryons suggested an association between karyotic state and genome-wide genetic relatedness among the sequenced isolates (Fig. 6C).

### A contemporary heterokaryotic lineage can be reconstructed from two distinct homokaryotic lineages

Given that heterokaryosis is a common feature of *B. lactucae*, we investigated whether heterokaryotic isolates could be reconstructed from combinations of homokaryotic isolates. For each heterokaryotic isolate, we randomly sampled 100,000 heterozygous sites and compared the observed allele-balance profile with profiles reconstructed from all pairwise combinations of homokaryotic isolates (Fig. 6D). We then quantified the fraction of heterozygous sites explained by each homokaryon pair and the median absolute allele-balance difference between observed and reconstructed profiles.

Most homokaryon pairs explained only an intermediate proportion of heterozygous sites in heterokaryotic isolates and produced substantial allele-balance differences (Fig. 6D). However, some homokaryon pairs explained nearly all heterozygous sites while simultaneously minimizing allele-balance differences. Notably, these pairs consisted of one homokaryon from karyotic group (KG) 1 and one homokaryon from KG3 and best reconstructed heterokaryons from KG2 (Fig. 6C, D; Table S5). This trend was consistent despite isolate-level variation in allele-balance profiles within each karyotic group (Fig. S9; Table S5).

To further evaluate whether KG2 heterokaryons could be reconstructed from KG1 and KG3 homokaryons, we generated synthetic heterokaryons by merging read alignments from pairs of putative homokaryons at approximately equal alignment depths (∼50X). These pairings included A19M2230 from KG1 combined with representative isolates from KG3 or from other genetic backgrounds (Fig. 6C, E). We then compared the resulting allele-balance distributions with that of A20M2242, a representative isolate from the heterokaryon-enriched KG2 group. Mixtures of KG1 and KG3 homokaryotic isolates produced allele-balance residuals sharply centered near zero, indicating close agreement with the observed heterokaryotic KG2 profile. In contrast, substituting homokaryotic isolates from other genetic backgrounds broadened the residual distributions and increased allele-balance differences. Therefore, at least one contemporary U.S. heterokaryotic group contains nuclear components derived from distinct sympatric homokaryotic lineages.

### *B. lactucae* shows substantial clonal population structure despite recombination

We examined how sexual recombination may contribute to regional population structure of *B. lactucae* using the standardized index of association (r̅_D_) as a genome-wide measure of multilocus association. Both European and U.S. populations showed significantly greater multilocus association than expected under locus-shuffled null distributions (*P* = 1×10^−4^ for both), indicating that neither population conforms to a model of free recombination and supporting a predominantly clonal population structure. Balanced resampling nevertheless revealed stronger multilocus linkage in U.S. populations than European populations: across 1,000 resamplings of 50 isolates per region and 5,000 SNPs, median r̅_D_ was 0.0169 in the U.S. and 0.0102 in Europe, with U.S. r̅_D_ exceeding European r̅_D_ in all resamples. This regional contrast persisted when analyses were restricted to inferred homokaryons, indicating that it was not driven by heterokaryotic genome composition. The regional contrast increased further after heterokaryons were excluded; the median r̅_D_ was 0.0225 in the U.S. and 0.0108 in Europe, with U.S. r̅_D_ exceeding European values in 99.8% of resamples. Although differences in sampling strategies may partly contribute to these patterns, both regions show substantial multilocus association consistent with clonal population structure, with comparatively greater breakdown of linkage in European populations.

To further compare genomic linkage between regions, we quantified LD as pairwise r^2^ using a shared SNP panel and 100 balanced subsamples of 50 isolates from each collection (Fig. S10). LD was greater in the U.S. collection across distances from 1 kb to 5 Mb, with U.S. r^2^ exceeding European r^2^ in all 100 matched subsamples at every representative distance examined. The difference was greatest over tens of kilobases and diminished at longer genomic distances. Similarly, mean interchromosomal r^2^ was also greater in the U.S. populations than European populations. Both European and U.S. populations exhibited pronounced distance-dependent LD decay, with linkage approaching interchromosomal background levels over megabase scales, consistent with the occurrence of sexual recombination within both populations (Fig. S10). The more rapid LD decay and weaker multilocus association in European populations are indicative of a greater contribution of sexual recombination. However, regional differences in sampling strategies, ancestral diversity and demographic history could also contribute to these patterns, precluding direct inference of differences in the frequency of sexual reproduction between regions.

### Loss of heterozygosity contributes to large-scale genetic variation among closely related isolates of *B. lactucae*

To investigate how LOH shapes *B. lactucae* populations over short evolutionary timescales, we grouped isolates using pairwise (1 - identity-by-state (IBS)) distance. We used an empirical threshold of 0.044, which encompassed isolates assigned to KG1, KG2, and KG3, as well as a Brazilian group that formed tight clusters in the NeighborNet analysis (Fig. 6C). At this cutoff, 60 isolates remained as singletons, whereas 98 isolates were assigned to 29 low-divergence groups (LDGs) (Fig. 7A; Table S4). Most LDGs contained a small number of isolates, with 24 groups containing only two to four isolates. Using a hidden Markov model developed for this study, we identified putative LOH tracts within each LDG, consistent with recent LOH events arising during the propagation of these closely related isolates (Table S4).

**Figure 7.**
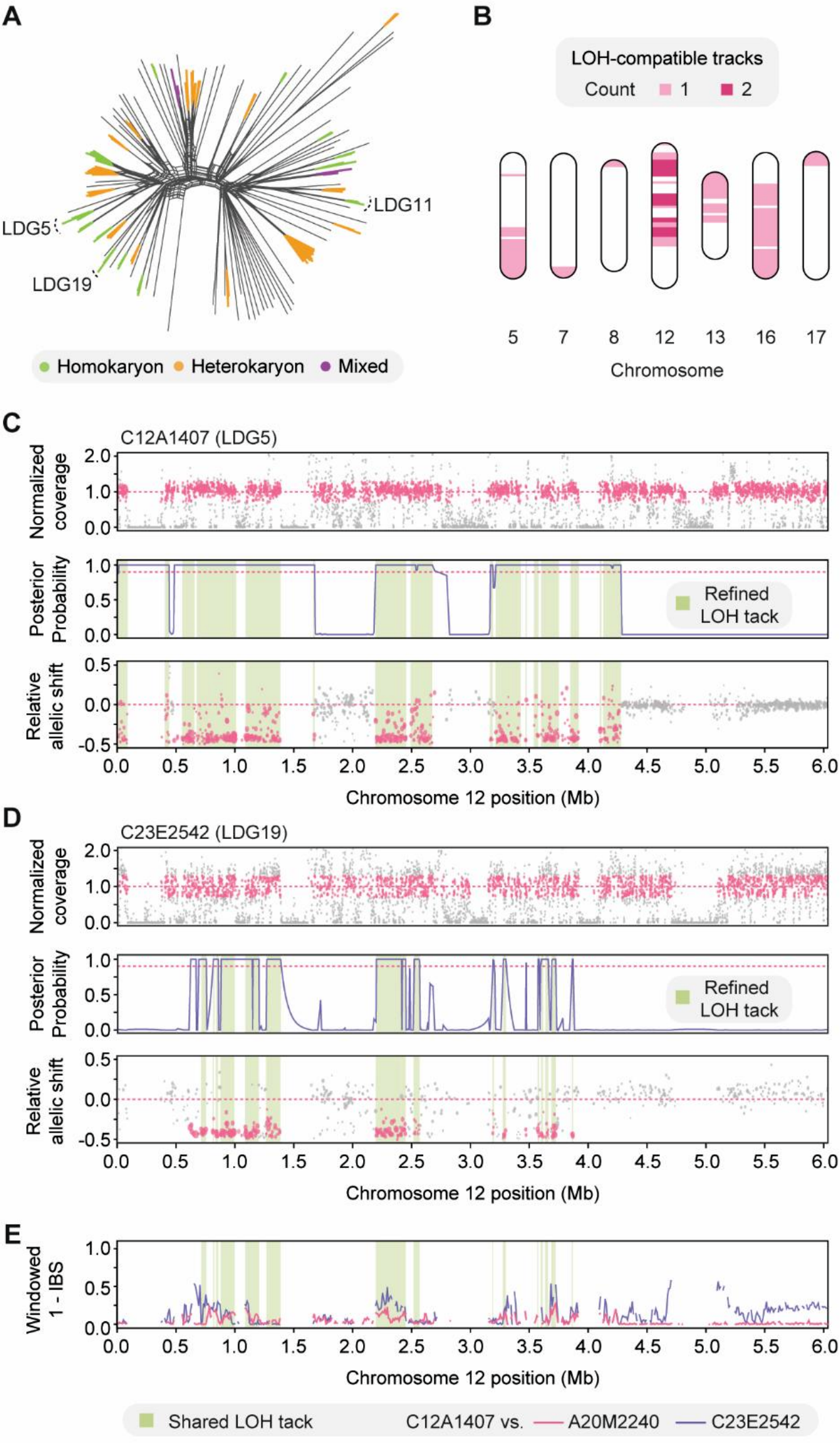
Loss of heterozygosity generates chromosome-scale genetic variation among closely related isolates of *Bremia lactucae*. (**A**) NeighborNet graph showing relationships among isolates assigned to low-divergence groups (LDGs). LDGs are colored according to their karyotic composition: homokaryon groups contain homokaryotic isolates, heterokaryon groups contain predominantly heterokaryotic isolates together with occasional ambiguously classified isolates, and mixed groups contain both homokaryotic and heterokaryotic isolates. The 60 isolates that remained singletons are shown in gray. (**B**) Chromosomal distribution of loss of heterozygosity (LOH)-compatible tracts detected among homokaryon LDGs. Only chromosomes containing detected tracts are shown, and color intensity indicates the number of tracts overlapping each genomic position. (**C** and **D**) Refined LOH inference across chromosome 12 for two pairs of California isolates C12A1407 relative to A20M2240 within LDG5 (C) and C23E2542 relative to C24E2792 within LDG19 (D). C23E2542 and C24E2792 were scored across 33 shared cultivars and showed 7 discordant virulence phenotypes. From top to bottom, panels show normalized read coverage, posterior probability of the LOH-compatible state, and relative allele shift. Windows with normalized coverage of 0.7-1.3X were retained for LOH inference. Posterior probabilities were estimated using a hidden Markov model, with the dashed horizontal line indicating the detection threshold of 0.90. Inferred tracts were subsequently refined to account for interruptions associated with coverage-filtered genomic regions. Relative allele shift summarizes changes in allele balance in the focal isolate relative to its within-LDG comparator. Green shading denotes refined LOH tracts. (**E**) Windowed genetic distance across chromosome 12 between C12A1407 and either the LDG5 isolate A20M2240 or the LDG19 isolate C23E2542. Pairwise genetic distance (1-IBS) was calculated in 10-kb windows containing at least 50 jointly called SNPs; lines are interrupted across windows that did not meet this threshold. Green shading indicates the 840 kb of overlapping putative LOH tracts in C12A1407 and C23E2542.

Among the 12 homokaryotic LDGs, five groups showed evidence of LOH (Fig. 7B). Only two groups were identified to exhibit LOH in heterokaryotic LDGs. Although the limited number of events precluded robust assessment of their genomic distribution or prevalence at scale, LOH occurred across a wide range of genomic scales, from terminal regions of chromosomes 7, 8, and 17, and to nearly entire chromosomes (chromosomes 5, 12, 13 and 16) (Fig. 7B).

An extensive case of LOH was observed in LDG5, where the homokaryotic isolate C12A1407 showed copy-neutral LOH spanning nearly the entire chromosome 12, whereas A20M2240 was heterozygous across this region (Fig. 7C). These two isolates had discordant virulence phenotypes on nine of the 17 cultivars scored for both isolates. The LOH signal extended from near the chromosome terminus to approximately 4.3 Mb but was resolved into 16 interrupted LOH tracts spanning approximately 2 Mb in total. These LOH tracts could have arisen independently; alternatively, their apparent fragmentation could reflect analytical artifacts. To help distinguish between these possibilities, we examined genomic regions within 5 kb of LOH tract boundaries and identified regions excluded by coverage filtering (20%), structural variant breakpoints (13%), or both (67%). These associations suggest that the fragmented tracts may represent fewer, larger LOH events whose continuity could not be fully resolved by short-read alignment to a divergent reference genome. Similarly, the European isolate BL35EU (2018) showed 46 LOH-compatible tracts spanning 1.9 Mb of chromosome 16 relative to BL33EU (2017) (Fig. S11). Of the 19 cultivars scored for both isolates, only RYZ910457 (*Dm52*) had a discordant virulence phenotype. Tract interruptions were frequently associated with structural-variant breakpoints, either alone (40%) or together with coverage-filtered genomic regions (38%). These examples demonstrated that LOH can generate chromosome-scale genetic variation among closely related isolates of *B. lactucae*.

### Convergent losses of heterozygosity reshape overlapping regions of chromosomes

Most putative LOH tracts were confined to individual LDGs (Fig. 7B). The exception was 840 kb of overlapping LOH regions distributed across multiple tracts on chromosome 12 in the California isolates C12A1407 (LDG5) and C23E2542 (LDG19) (Fig. 7C-E). If these tracts reflected inheritance of the same homozygous haplotype, pairwise genetic distance (1-IBS) between the isolates should decline consistently within the overlapping regions relative to the surrounding chromosome. However, no such reduction was observed, and their genetic distance often remained greater than that between C12A1407 and the LDG5 isolate A20M2240 (Fig. 7E). Moreover, 13% of jointly called SNPs within the overlapping regions were homozygous for opposite alleles in C12A1407 (LDG5) and C23E2542 (LDG19) compared with only 0.01% between C12A1407 and A20M2240 (LDG5). These results indicate that different chromosome 12 haplotypes underwent LOH independently, producing LOH across overlapping genomic regions in distinct lineages.

### *B. lactucae* races are virulence phenotypes and not necessarily evolutionary lineages

*B. lactucae* isolates designated by IBEB as race type isolates represent resistance-breaking phenotypes that overcame deployed *Dm* genes and are therefore important for guiding the release of cultivars with defined resistance. To better understand the evolutionary relationships among these races, we constructed a network integrating genome-wide relatedness with virulence phenotype similarity (Fig. 8A). Analysis of this network revealed that phenotypically similar isolates were strongly enriched among genetically related isolates: isolate pairs with highly similar virulence profiles were direct genotype-network neighbors approximately four times more often than expected by chance. This enrichment remained significant after phenotype identities were permuted within geographic regions (Europe, U.S., and Brazil) (*P* < 1×10⁻⁴ for each region; N = 9,999). Thus, genome-wide ancestry contributes substantially to virulence structure. Phenotypic similarity, nevertheless, was not confined to closely related genomic backgrounds, and many highly similar virulence profiles connected distinct genotype-network components. This pattern was particularly evident among the designated European type isolates (Fig. 8A). As a group, these isolates spanned broad European genetic diversity rather than forming a single lineage, although several specific pairs were closely related in both genotype and phenotype, such as BL33EU-BL35EU and BL23EU-BL24EU (Fig. 8A).

**Figure 8.**
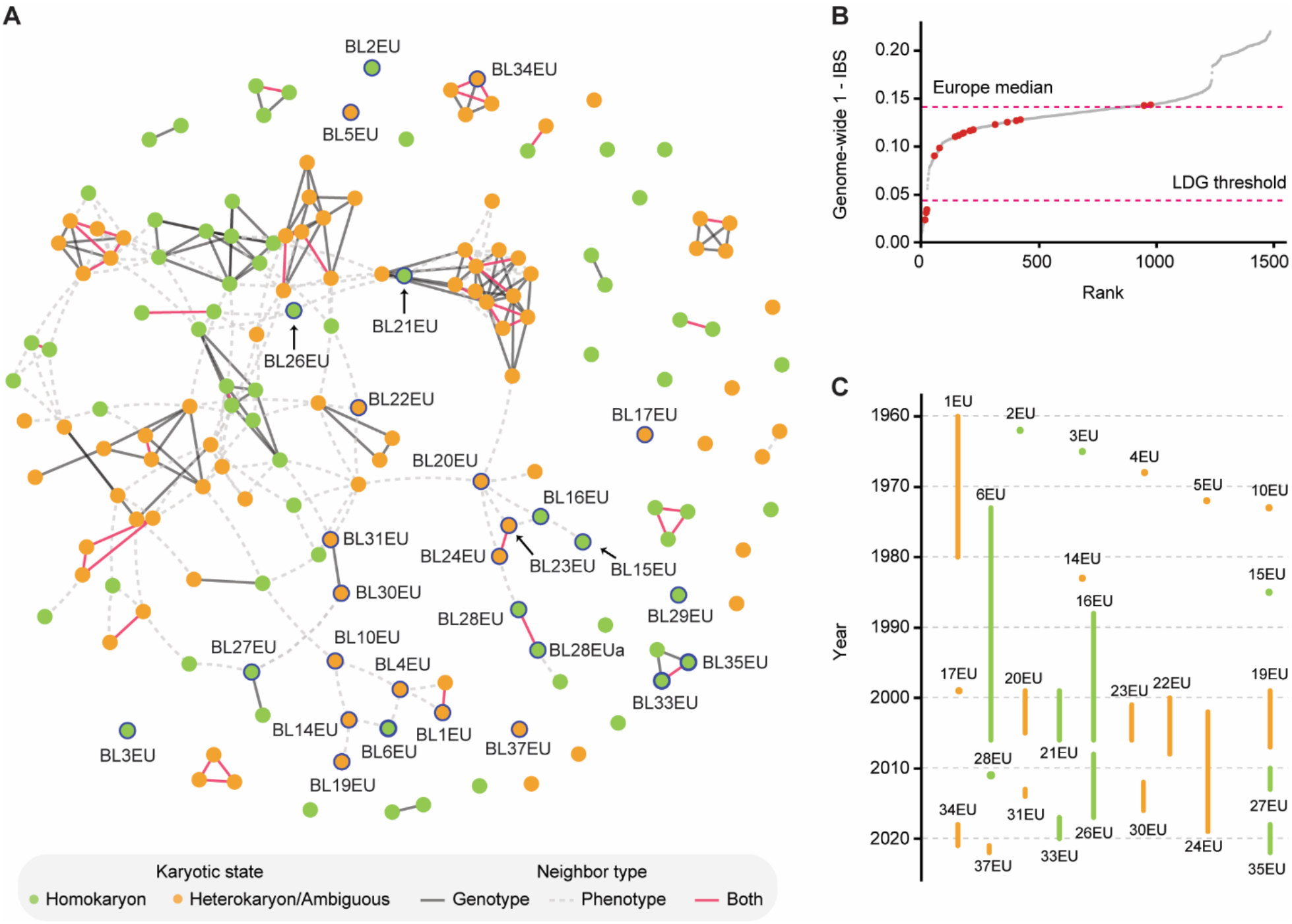
*B. lactucae* race designations are partially coupled to genome-wide genotype and temporal detection history. (**A**) Network integrating genome-wide relatedness (1 - IBS ≤ 0.044) with virulence phenotype similarity (Gower distance ≤ 0.10 and ≥ 13 shared differential cultivars) among sequenced isolates. For both distance metrics, up to three nearest neighbors were chosen. Nodes are colored by karyotic states. Edges indicate genotype-related neighbors, phenotype-related neighbors, or pairs that are neighbors in both networks. Named European type isolates are labeled. (**B**) Genome-wide genetic distance (1 - IBS) for all pairwise combinations of European isolates, ranked from lowest to highest, with phenotypically similar pairs of European type isolates highlighted in red. Dashed horizontal lines indicate the low-divergence-group (LDG) threshold (0.044) and the median pairwise distance among all European isolates. (**C**) First- and last-detected years for each designated European type isolate based on historical race-level phenotype records. Vertical line segments span the detection window of each race. Isolates are colored by karyotic states.

Because this network restricts each isolate to its three nearest neighbors (K = 3), it can understate genotypic-phenotypic relatedness among isolates that fall just outside that threshold. We therefore also compared continuous, unthresholded pairwise genomic distances among phenotypically similar race isolates against the full pairwise distribution for the European collection (Fig. 8B). Phenotypically similar race isolate pairs had significantly lower genomic distance than the rest of the European background (Wilcoxon rank-sum test, *P* = 3×10⁻⁶), but this signal resolved into three distinct tiers: three pairs (BL33EU-BL35EU, BL23EU-BL24EU, and BL28EU-BL28EUa) fell within the near-clonal range defined for LDGs; most fell below the European median but above this near-clonal threshold, consistent with more distant relatedness; and two pairs were statistically indistinguishable from randomly paired European isolates (BL21EU-BL26EU and BL27EU-BL30EU), indicating that these races were not directly derived from one another.

We next examined the temporal occurrence of type isolates for European races (Fig. 8C; Table S1). These detection windows were inferred from historical race-level records based on phenotypes rather than observations of the specific sequenced isolates and may therefore be influenced by sampling intensity and reporting effort. The near-clonal and moderately related pairs were compatible with their belonging to the same or recently diverged lineages, given their overlapping detection windows. The moderately related pairs (BL16EU-BL20EU, BL16EU-BL23EU, BL20EU-BL23EU, and BL20EU-BL24EU) spanned overlapping multi-year windows, consistent with within-lineage diversification over time rather than independent origins. The detection windows of the genomically unrelated pair BL21EU-BL26EU were similarly non-overlapping, whereas those of another pair (BL27EU-BL30EU) showed partial temporal overlap despite the absence of any detectable genomic relatedness. Therefore, temporal co-occurrence and genomic relatedness are frequently but not always concordant.

The three near-clonal pairs may provide insight into how distinct race phenotypes arise through asexual diversification within lineages (Fig. 8B). Among the cultivars on which both compared isolates were scored, BL33EU (2017) and BL35EU (2018) differed solely in virulence on RYZ910457 (*Dm52*); BL28EU (2011) and BL28EUa (2018) on UCDM14 (*Dm14*); and BL23EU (2001) and BL24EU (2002) on Dandie (*Dm3*) and Colorado (*Dm18*). Notably, the phenotypic difference between BL33EU and BL35EU coincided with a period of increasing virulence on cultivars carrying *Dm52* in Europe (Fig. 2F), consistent with host selection favoring the phenotype of BL35EU. In the other two pairs, the later isolates exhibited virulence phenotypes more prevalent in Europe at the time. The inferred karyotic state was conserved within all three pairs, with only BL23EU and BL24EU being heterokaryotic (Fig. 8A), indicating that phenotypic diversification was not accompanied by detectable transitions in karyotic state. These phenotypic differences may instead reflect genetic changes at individual avirulence loci. Notably, BL35EU exhibited extensive LOH on chromosome 16 relative to BL33EU (Fig. S11), suggesting a potential mechanism by which existing virulence alleles could become homozygous. The observed LOH provides a candidate region for the identification of the corresponding avirulence locus.

Together, these results indicate that race phenotypes are only partially coupled to genetic ancestry and therefore do not necessarily represent discrete evolutionary lineages. Resistance-breaking phenotypes have occurred on divergent genotypes, supporting repeated selection for virulence phenotypes rather than dissemination of a single successful genotype alone. Race designations therefore remain useful descriptions of resistance-breaking capacity but provide incomplete information about pathogen ancestry and epidemiological history. Integrating phenotypic variation with genotype at individual virulence and avirulence loci will be important for determining how these resistance-breaking states have arisen and spread across major lettuce-producing regions.

## Discussion

Pathogen evolution in agricultural environments is shaped by not only the continual *de novo* generation of novelty but also the redistribution, preservation, and selective expansion of extant diversity^28,29^. The evolutionary potential of plant pathogen populations depends on population size, gene flow, reproductive system, mutation, and standing variation, all of which influence the probability that pathogens will overcome deployed resistance genes^28^. The geographic distribution and relative isolation of host populations can further shape pathogen evolution by influencing opportunities for dispersal, genetic exchange, and local adaptation. *B. lactucae* provides an informative eukaryotic system for studying these processes because it undergoes mutation, clonal propagation, sexual recombination, and heterokaryosis within a pathosystem impacted by repeated deployment of host resistance genes. By integrating more than 200,000 virulence assays from over 10,000 isolates spanning four decades with genomic data from more than 200 isolates, we generated an extensive resource for investigating pathogen evolution. Together, these data show that contemporary *B. lactucae* diversity is the result of several migrations, persistence of historical alleles, variation in nuclear composition, and recurrent expansion of distinct virulence phenotypes under changing resistance regimes.

### Historical surveillance and ascertainment bias may impact the resolution of regional comparisons

Despite the extensive geographic and temporal coverage of our datasets, differences in sampling density and collection strategies across regions and years complicate interpretations of our results. European isolates were enriched for those exhibiting resistance-breaking or novel virulence phenotypes and sequencing emphasized race type isolates with resistance-breaking phenotypes. In contrast, U.S. sampling was more opportunistic and focused on isolates causing epidemics; sequencing included isolates with unusual virulence phenotypes and representatives of individual outbreaks or temporal diversity as well as resistance-breaking events. Consequently, some of the regional differences in phenotypic and genomic diversity, population structure, and multilocus linkage may reflect differential ascertainment bias rather than, or in addition to, true differences in diversity. If European populations do harbor greater diversity, consistent with the proximity of Europe to the center of diversity of *Lactuca*^16^ and the much longer history of lettuce cultivation in Europe than in the Americas^19^, selective collection would itself be more likely to detect that diversity, making ascertainment bias partly a consequence of the biological signal rather than an independent source of bias. Likewise, if the geographic concentration of lettuce production in the U.S. favors localized epidemics and recurrent expansion of successful genotypes, the predominance of such genotypes in opportunistic sampling may partly reflect underlying population dynamics. The B₁-I and B₁-II groups illustrated this coupling (Fig. 3). In Monterey County, periods of intense disease would generate both greater pathogen abundance and greater sampling effort, so episodic increases in closely related isolates could reflect clustered collection from local outbreaks, genuine expansion of successful lineages, or both. Although the relative contributions of sampling and biological processes cannot be readily disentangled, the observed patterns are still informative about the evolutionary dynamics of the pathogen.

### Genetic diversity is generated, maintained, and reshaped across multiple biological scales

Our results support that the evolutionary potential of *B. lactucae* is distributed across multiple biological scales. At the broadest scale, migration redistributes genetic variation among continents, while temporal sampling shows that substantial historical variation can persist even as multilocus genotypes turn over. In the U.S., a historical lineage sampled primarily in 1982 and the 1990s occupied a genomically distinct position from the modern population, yet approximately 98% of its SNP alleles were retained among contemporary isolates, indicating persistence of allelic variation despite subsequent turnover in multilocus composition (Fig. 5). Thus, changes in virulence phenotypes need not entail simultaneous loss of the underlying genetic variation. Together with evidence of intercontinental migration of European- and U.S.-associated genotypes, these data show that genetic variation can persist through population turnover and be redistributed among geographically separate populations.

The organization of this variation also differs among populations. Both European and U.S. populations retained substantial multilocus association, supporting predominantly clonal population structures, but linkage was more prevalent in the U.S. Conversely, the greater breakdown of linkage in Europe is consistent with a greater historical contribution of recombination, although differences in demographic history and ascertainment preclude direct comparison of regional rates of sexual reproduction. These reproductive and demographic processes determine the genomic backgrounds in which selection acts. Clonal propagation can preserve successful multilocus combinations and rapidly amplify them, whereas recombination can generate new combinations of standing alleles. The historical virulence data show the phenotypic consequences of these dynamics: resistance deployment was repeatedly followed by increases in corresponding virulence, while virulence associations differed between regions and changed through time (Fig. 2). Moreover, similar adapted phenotypes have arisen on different genomic backgrounds, suggesting that selection repeatedly drew upon extant variation rather than requiring dissemination of a single resistance-breaking lineage (Fig. 8). Consequently, a *B. lactucae* race is better understood as a defined virulence phenotype rather than a discrete evolutionary lineage.

Variation can also be maintained and reorganized through heterokaryosis (Fig. 6). The reconstruction of contemporary U.S. heterokaryons from two distinct homokaryons indicates that field populations can exhibit combinations of nuclear variation that would be obscured by treating each isolate as a single genotype. At a finer scale, LOH can affect chromosomal regions of varying sizes within closely related lineages (Fig. 7). Importantly, our analysis specifically examined LOH among low-divergence isolates, focusing on recent genomic restructuring within likely clonal population lineages rather than historical signatures accumulated across divergent backgrounds. Yet, even over this short evolutionary timescale, we detected near-chromosome-scale LOH, demonstrating that extensive genomic restructuring can arise among otherwise closely related isolates. Thus, heterokaryosis and LOH provide mechanisms by which diversity can be maintained or reorganized even during clonal propagation.

### Karyotic diversity is more complex than discrete homokaryotic and heterokaryotic states

Our analyses demonstrate that karyotic variation is an important contributor to evolutionary potential in *B. lactucae* (Fig. 6). Initial products of sexual reproduction are homokaryotic; however, subsequent events can result in auto- and allo-heterokaryons^15^. Previous studies also showed that heterokaryosis is common in *B. lactucae*, that heterokaryotic isolates can stably propagate asexually, and that genetically distinct nuclei within a single isolate can contribute distinct virulence phenotypes and fitness effects^14,15^. Our results expand and extend these observations: genetically distinct nuclei can propagate independently in homokaryotic lineages (KG1 and KG3) and coexist within a heterokaryotic lineage (KG2). The oldest sequenced representatives of all three groups were collected from Monterey in 2014, indicating that these distinct karyotic groups were contemporaneous and sympatric.

Sampled isolates displayed continuous variation in genome-wide allele balance (Fig. 6), indicating that a binary classification underestimates the complexity of nuclear compositions in *B. lactucae*. This is supported by inferred homokaryotic isolates 1825EZ and 1834EZ in KG3, which are derivatives of the predicted homokaryons A16C1825 and C16C1834 in KG1, respectively, after being cultured (filtered) on a differential resistant cultivar. The recovery of genetically distinct homokaryons from apparently homokaryotic progenitor isolates indicates that some predicted homokaryons may retain minor nuclear constituents not detected by genome-wide analyses. Consistent with this possibility, individual isolates within KG1, KG2, and KG3 showed distinct allele-balance profiles, indicating isolate-level variation in the relative contributions of nuclear constituents (Fig. S9). Such minor nuclear components could increase in frequency due to stochastic changes during infection from single multinucleate conidia or through host-mediated selection. Consequently, some inferred homokaryons in our study may not contain exclusively one nuclear genotype but may instead represent isolates in which one nuclear genotype strongly predominates.

### Multiscale organization of genetic diversity and host-mediated selection facilitate pathogen adaptation

Altogether, our findings help reconcile the strong clonal structure of *B. lactucae* populations with their substantial phenotypic variability over time. Genetic variation maintained and reorganized across populations, genomes, nuclei, and chromosomes provides a dynamic substrate for host-mediated selection. As resistant lettuce cultivars are deployed, selection can favor different combinations of extant variation, contributing to regional differentiation in virulence, temporal turnover in population composition, and rapid increases in corresponding virulence frequencies. Evolutionary responses to resistance deployment therefore depend not only on the generation of new mutations but also on the amount, organization, and accessibility of pre-existing genetic variation. This genetic diversity generated and maintained by a variety of mechanisms helps explain the capacity of *B. lactucae* to rapidly overcome host resistance despite predominantly clonal propagation.

## Materials and Methods

### Collection and maintenance of isolates

*B. lactucae* isolates were collected from single lesions on cultivated lettuce and, occasionally, *L. serriola*. Isolates from both the western U.S. and Europe were primarily obtained by laboratory members and collaborators from commercial fields and experimental plots. Isolates were maintained by serial inoculation onto seven-day-old seedlings grown in tissue culture boxes (Magenta™, Sigma-Aldrich, St. Louis, MO) containing filter paper (Whatman™ 3MM Chromatography Paper, Cytiva, Marlborough MA) and Hewitt’s solution^30^. Isolates were maintained on either cv. Cobham Green or cv. Green Towers, both of which lack known *Dm* genes. Inoculum was prepared by rinsing asexual spores off seedlings with deionized water, pelleting the spores at 1,000 x *g* for 10 minutes at 4-10°C, and resuspending them in deionized water to give a final inoculum concentration of 1-5 x 10^4^ spores/mL. Inoculum was then applied to the seedlings using a fine spray mister. All transfers were performed in a sterile recycling P1 containment hood to prevent cross-contamination. Cultures were incubated at 15°C with a 12 h light/12 h dark cycle. Isolates were stored at -80°C as spore pellets.

### Determination of virulence phenotype and race

Virulence phenotypes were determined for western U.S. and European isolates using a differential set of lettuce cultivars carrying distinct *Dm* genes^5,24,25^. The differential set was updated over time by adding cultivars carrying newly deployed *Dm* genes and removing those that became uninformative because all isolates were virulent on them^31^. Inoculum was prepared, and seedlings were inoculated and maintained as described above. Isolates were evaluated at 7, 11, and 15 days post-inoculation (dpi). Reactions were scored based on the 3rd day after the susceptible check (cv. Cobham Green or Green Towers) reached 100% sporulation or at 15 dpi, using the following criteria: “+” for profuse sporulation on most or all seedlings; “(+)” for reduced sporulation; “%” for a mixed response; “(-)” for sparse sporulation or necrosis; and “-” for no sporulation.

Isolates were classified as a U.S. or European race if their virulence phenotype matched that of the races designated by IBEB^31^. Virulence reactions corresponding to *Dm11* and *Dm18* were excluded when assigning isolates to early U.S. races (Bl:1US-Bl:4US) due to incomplete historical data. Isolates whose virulence phenotypes did not match those of any designated U.S. or European races were classified as “novel”.

### Determination of mating type

Mating type was determined by co-inoculating each test isolate with isolates of known mating types (B₁: SF5 or C14C1485; B₂: C82P24, C14C1486, or C98O622b) onto 7-day-old, detached cotyledons of a susceptible cultivar (Cobham Green or Green Towers). The test isolate was also inoculated alone. Cultures were incubated at 15°C with a 12 h light/12 h dark cycle for 10 days and then transferred to room temperature in the dark. Co-inoculation of isolates of opposite mating type resulted in profuse production of oospores at 14 dpi^9^. Isolates that produced oospores when cultured alone were classified as homothallic^32^.

### Statistical analyses of virulence phenotypes

Virulence phenotypes were encoded on an ordinal scale from 0 to 4 in the following order: −, (−), %, (+), and +. For binary analyses, + and (+) were classified as virulent, − and (−) as avirulent, and mixed reactions (%) as missing. Pairwise phenotypic distances between isolates were calculated as Gower dissimilarities using only differential cultivars on which both isolates were scored^33^. Comparisons between regions, years, or other groups were restricted to differential cultivars sufficiently represented in each group being compared.

Statistical analyses included PERMANOVA and PERMDISP for differences in phenotype composition and dispersion^34,35^, balanced resampling for regional comparisons of diversity and richness, and rank-biserial effect sizes with temporally blocked bootstrap confidence intervals for cultivar-specific regional contrasts. Bray-Curtis dissimilarities were used to calculate temporal turnover^36^. Associations between virulence reactions on differential cultivars were quantified using phi coefficients^37^ and summarized as virulence-association networks, with community structure evaluated relative to randomized networks. Mantel tests and time-adjusted PERMANOVA were used to distinguish geographic from temporal contributions to phenotype structure within the U.S.^38^.

### DNA extraction, library preparation, and sequencing

Isolates were inoculated onto seven-day-old lettuce seedlings grown in a sterile environment and incubated as described above. Spores were collected as previously described^39^. DNA extraction and library preparation protocols were progressively updated over the course of this study to accommodate low amounts of input samples. From the beginning of the study through 2019, genomic DNA was isolated using a modified cetyltrimethylammonium bromide (CTAB) method^14,40^. Beginning in 2019, genomic DNA was extracted using the DNeasy PowerSoil Pro Kit (Qiagen) according to the manufacturer’s instructions. From the beginning of the study through 2018, paired-end libraries were constructed with New England Biolabs reagents (NEB; Ipswich, MA, USA)^41^. Fragments ranging from 400 to 600 bp were size-selected via agarose gel electrophoresis. From 2018 to 2019, DNA fragmentation and library preparation were performed using the KAPA HyperPrep Kit (Roche Sequencing Solutions), which used enzymatic shearing. From 2019 to 2021, libraries were prepared using the NxSeq UltraLow DNA Library Kit (Lucigen Corp., Middleton, WI, USA), following the manufacturer’s specifications. From 2022 onward, libraries were prepared using the NEBNext UltraExpress FS DNA Library Prep Kit (NEB, Cat. No. E3340).

### Mitochondrial genome assembly

The mitochondrial genome of SF5 was assembled using SeqMan NGen v4.1.2 (https://www.dnastar.com/), and the resulting contigs were screened for mitochondrial genes with the mitochondrial genome of *Phytophthora ramorum* as a reference (DQ832718)^42^. Mitochondrial contigs were extracted and reassembled using the small template assembly option of SeqMan NGen to extend the ends of the contigs and close gaps. Coverage in the assembly was screened manually. Contigs were broken and then reassembled when gaps, areas of low coverage, or inconsistencies were observed. This iterative process was repeated until the entire mitochondrial genome was assembled. The number of tandem repeats was approximated based on read depth.

### Read mapping and processing

Raw paired-end sequencing reads were quality-filtered and adapter-trimmed using fastp v1.0.1^43^. Trimmed reads were aligned to the *B. lactucae* SF5 reference genome, including the mitochondrial genome, using BWA-MEM v2.2.1 with default parameters^44^. When multiple sequencing libraries were available for a single isolate, alignments were merged before downstream processing. The resulting alignments were sorted and indexed using samtools v1.23.1^45^. PCR and optical duplicates were identified and marked using Picard MarkDuplicates v3.0.0.

### Variant calling and filtering

Variants were jointly called from duplicate-marked alignment files using bcftools v1.23.1^46^. Mitochondrial variants were called assuming haploidy. The resulting VCF was restricted to SNPs and filtered to retain sites with QUAL ≥ 30 and missingness < 30%. Nuclear variants were called assuming diploidy. The nuclear VCF was restricted to biallelic SNPs and filtered to retain sites with QUAL ≥ 30. Genotypes supported by fewer than 5 reads were set to missing. Allele count, allele frequency, minor allele frequency, and missingness tags were then recalculated using BCFtools +fill-tags. Nuclear SNPs were retained in the final dataset if site missingness was < 20% and both alleles were observed at least twice across the dataset.

### Mitochondrial population structure

Phylogenetic relationships among mitochondrial haplotypes were inferred from the filtered mitochondrial SNP dataset. The VCF file was converted to PHYLIP format using vcf2phylip^47^. Maximum-likelihood phylogenetic inference was performed with RAxML-NG v2.0.0^48^. PCA of mitochondrial SNPs was performed using PLINK v2.0.0-a.6.9LM^49^.

### Nuclear population structure and diversity

LD pruning was performed using PLINK v2.0.0-a.6.9LM with a 50-variant window, 10-variant step size, and r² threshold of 0.2^49^. PCA and admixture analyses were performed on the LD-pruned SNP set. Admixture proportions were estimated using ADMIXTURE v1.3.0 for K = 2 to 10^50^. NeighborNet analysis was performed using genome-wide pairwise distances (1-IBS) calculated from the filtered nuclear SNP dataset with PLINK v1.9.0-b.8 (--distance square 1-ibs)^51^. The resulting distance matrix was exported in NEXUS format for visualization in SplitsTree v6.5.1^52^.

Nuclear genetic diversity was compared between 50 European and 85 U.S. isolates using the complete filtered biallelic SNP dataset. Five genetically divergent French isolates were excluded from the European population for this comparison. Observed heterozygosity and unbiased expected heterozygosity were averaged across called genotypes. To account for unequal population sample sizes, allelic richness and private allelic richness were rarefied to 80 gene copies per population at loci with sufficient genotype data in both groups.

### Relationships among geographically sampled populations

Genetic relationships between isolates sampled from other geographic regions and the major European- and U.S.-associated lineages were evaluated using ADMIXTOOLS 2^53^. Outgroup f_3_ statistics were calculated for each sampled population, with European or the U.S. population as source population and IL4 or the divergent French population as the outgroup. Pairwise qpWave tests were then used to assess whether population pairs were statistically distinguishable relative to both outgroups.

### Temporal persistence of genetic variation within the U.S. population

To assess the temporal persistence of genetic variation within the U.S., 85 isolates were assigned to four groups based on their collection years and positions in the nuclear PCA and NeighborNet analyses: two historical groups (N = 2 and 12), a group of more recently collected isolates genetically related to the second historical group (N = 8), and the dominant modern population (N = 63). Allelic retention was quantified between the historical groups and the modern population, between the early and late subsets of the second historical group, and between its late subset and the modern population. For each directional comparison, alleles occurring at a frequency of at least 5% in the focal group were considered informative and classified as retained if detected in at least one isolate from the comparison group. Genetic similarity was further evaluated using pairwise genetic distances (1 - IBS) calculated genome-wide and within 500-kb windows containing at least 100 jointly called SNPs.

### Karyotic state and heterozygosity analyses

To evaluate heterozygosity and infer karyotic state, confidently mappable genomic regions were first identified for each isolate. Duplicate-marked BAM files were filtered to retain primary alignments with mapping quality ≥30 using SAMtools v1.23.1^45^, and read depth was summarized in 5-kb windows using mosdepth v0.3.10^54^. For each isolate, nuclear windows with normalized coverage between 0.7X and 1.3X of the genome-wide median were retained for downstream analyses to minimize artifacts caused by uneven coverage and repetitive regions. Variants within confident windows were then extracted from the joint nuclear SNP dataset using BCFtools v1.23.1^46^. Heterozygosity was estimated as the number of biallelic heterozygous SNPs per confidently callable base pair. Allele balance was calculated for biallelic heterozygous SNPs with total allele depth ≥10 as the alternate allele depth divided by the sum of reference and alternate allele depths. The resulting allele-balance distributions were used to distinguish isolates with homokaryon-like profiles from those with heterokaryon-like profiles. Karyon classifications were further evaluated using VCFvariance^27^, implemented from FreeBayes v1.3.10 variant calls generated with minimum base quality 20 and minimum mapping quality 30, excluding the mitochondrial genome^55^.

### Loss of heterozygosity analysis

Pairwise genome-wide genetic distances were calculated as (1 - IBS) using PLINK v1.9.0-b.8. LDGs were identified using farthest-neighbor filtering in poppr v2.9.8, equivalent to complete-linkage clustering, with a distance threshold of 0.044^56^. To identify LOH-compatible regions within LDGs, read depth was calculated in 1-kb windows and normalized by each isolate’s median nuclear coverage. Windows with normalized coverage of 0.7-1.3x and at least 50% of bases covered at ≥10x were retained. For every pair of isolates within an LDG, the difference in median minor-allele balance was calculated in 3-kb bins using genotypes supported by ≥15 reads. Bins containing at least 10 informative sites and showing a consistent directional shift were retained as candidate evidence for LOH.

We developed a pair-specific HMM to distinguish sustained directional allele-balance shifts from background variation. The observation for each genomic bin was the signed difference in median minor-allele balance between the two isolates, with positive and negative values indicating that the first or second isolate, respectively, was more homozygous. Four alternative models were fitted: background only, background plus a positive-shift state, background plus a negative-shift state, and background plus both directional states. Background observations were modeled with a Student’s t-distribution centered at zero to accommodate heavy-tailed noise, whereas directional states were modeled with Gaussian distributions having separately estimated means and variances. Transition probabilities were parameterized through expected background and LOH-state durations. Models were fitted by maximum likelihood using bounded optimization from multiple starting values, and the lowest-BIC model with identifiable directional states was selected. Directional states whose estimated means remained at the imposed boundaries or were insufficiently separated from the background were rejected in favor of a simpler model. Posterior state probabilities were calculated using the forward-backward algorithm. LOH-compatible tracts were defined as consecutive bins with posterior probability ≥0.90, required to span at least 9 kb and contain informative observations in at least 40% of their bins, and were trimmed or split across terminal missing bins and internal missing-data gaps exceeding 15 kb.

Pairwise tracts were subsequently aggregated into LDG-level events while limiting each LDG to one contribution per genomic bin. Structural-variant breakpoints identified with Manta v1.6.0 were compared with interruptions and boundaries of selected tracts^57^. To distinguish shared ancestry from convergent LOH, pairwise (1 - IBS) and opposite-homozygous genotype frequencies were compared within overlapping LOH-compatible regions. Chromosome-level genetic distances were summarized in 10-kb windows containing at least 50 jointly callable SNPs.

### Recombination and linkage disequilibrium analyses

Linkage disequilibrium and multilocus association were compared between the European and U.S. populations using the filtered nuclear SNP dataset. The standardized index of association r̅_D_ was calculated in poppr from 5,000 randomly selected LD-pruned SNPs^56^. Regional differences were evaluated using 1,000 balanced resamples of 50 isolates per region and, separately, 23 homokaryons per region. Significance within each population was assessed by independently permuting genotypes among isolates at each locus 9,999 times. Distance-dependent LD was calculated as unphased r² in PLINK v2.0.0-a.6.9LM using SNPs with minor-allele frequencies of at least 0.05 in both regions and 100 matched subsamples of 50 isolates per region^49^. Mean r² was summarized in 1-kb bins up to 500 kb and in 50-kb bins up to 5 Mb. Interchromosomal LD was estimated from two million randomly sampled pairs of SNPs on different chromosomes using a fixed, spatially distributed panel of 5,000 shared SNPs. Regional estimates and differences were summarized across matched subsamples using medians and empirical 2.5th-97.5th percentile intervals.

### Genotype-phenotype network analysis

To evaluate correspondence between genome-wide relatedness and virulence phenotype, we constructed complementary nearest-neighbor networks for sequenced isolates with available phenotype data. Genomic dissimilarity was measured as 1 - IBS and phenotypic dissimilarity was calculated using Gower distances across differential cultivars on which both isolates were scored. Phenotypic comparisons required at least 13 shared cultivars. For each isolate, up to three nearest neighbors were retained within distance thresholds of 0.044 for genotype and Gower distance 0.10 for phenotype. Edges were classified as genotype-only, phenotype-only, or shared between the two networks, and nodes were annotated by inferred karyotic state.

## Contributions

K.S. designed and performed data analyses and composed the manuscript. C.A. compiled and analyzed phenotypic data. J. S. compiled the data on resistance gene deployment. K.C. organized and performed DNA extractions and preparation of sequencing libraries. H.X. maintained the Bremia database. M.Z., E.L., D.Z., O.O., A.B., J.G., C.T., M.N., A.K., and E.D. managed the project and generated and analyzed phenotypic data over the past 45 years (in chronological order). D.S. compiled the IBEB-EU data. K.F. updated the nuclear reference genome for SF5. F.M. assembled the mitochondrial genome for SF5. R.M. conceived and supervised the research, interpreted the data, and edited the manuscript.

## Acknowledgements

We thank the members of IBEB-US and IBEB-EU for contributing phenotypic data of the European and U.S. isolates. We thank Terry Schettini and Sarah Brown for their contribution to phenotyping. We thank Carlos Caprio and Carolina Franco for providing Brazilian isolates and Brigitte Maisonneuve for sharing French isolates. We thank Elizabeth Haswell for editing the manuscript. We also thank the many undergraduate students who contributed to phenotyping over the past four decades, including but not limited to: Andreina Urrutia Gonzalez, Angela (Wei) Qi Tan,, Carrissa Lam, Gloria (Ganju) Chen, Katie McCann, Kaityln Low, Lola Stephens, Megan Gastelum, Michelle Zhou, Natalie Hnyp, Noel Jambon, Shivan Seneviratne, and Xylina Rusit. The work since 1982 was supported by awards from the California Leafy Green Research Board. Coding and data analyses were assisted by ChatGPT-5.5 and Claude Sonnet 5.

## Data Availability

All sequencing datasets generated and analyzed in this study are available in the NCBI Sequence Read Archive (SRA) under BioProject accession PRJNA387192. All scripts and computational workflows used for data processing and analysis are available at GitHub: https://github.com/s-kyungyong/bremia-evolution. Jointly called variant outputs have been deposited in Zenodo: https://doi.org/10.5281/zenodo.21223912. The mitochondrial genome (QB421375) is also available through the NCBI. Raw *Bremia* metadata and phenotypes are hosted at: https://bremia.ucdavis.edu/bremia_database_main.php.

## Supplementary Information

**Table S1.** Meta phenotype datasets for isolates of *Bremia lactucae*

**Table S2.** Pairwise virulence associations among lettuce differential cultivars in European and U.S. populations of *Bremia lactucae*

**Table S3.** History of *Dm* gene deployment

**Table S4.** Metadata for sequenced isolates of *Bremia lactucae*

**Table S5**. Best-matching homokaryon pairs for reconstruction of heterokaryotic allele-balance profiles

**Figure S1.** Temporal and geographic distribution of virulence phenotypes revealed by t-SNE

**Figure S2**. Phenotypic richness between European and U.S. *Bremia lactucae* populations across clustering thresholds

**Figure S3.** Temporal distribution of mating types among *Bremia lactucae* isolates from Arizona and California

**Figure S4.** Temporal dynamics of B₁ frequency across California counties

**Figure S5**. Sequence diversity across the variable mitochondrial sites of *Bremia lactucae*

**Figure S6**. Sequencing depth and genome coverage of *Bremia lactucae* whole-genome sequencing datasets

**Figure S7.** ADMIXTURE model selection and ancestry inference

**Figure S8.** Principal component analysis of genome-wide allele-balance profiles colored by isolate metadata

**Figure S9**. Allele-balance density distributions for karyotic groups

**Figure S10**. Linkage disequilibrium decays more in European and U.S.

**Figure S11**. Chromosome-scale loss of heterozygosity in European isolates

