## Supplemental Figures for "Four decades of virulence phenotypes and genomes reveal the evolutionary processes that shape resistance-breaking variants of the lettuce downy mildew pathogen *Bremia lactucae*"

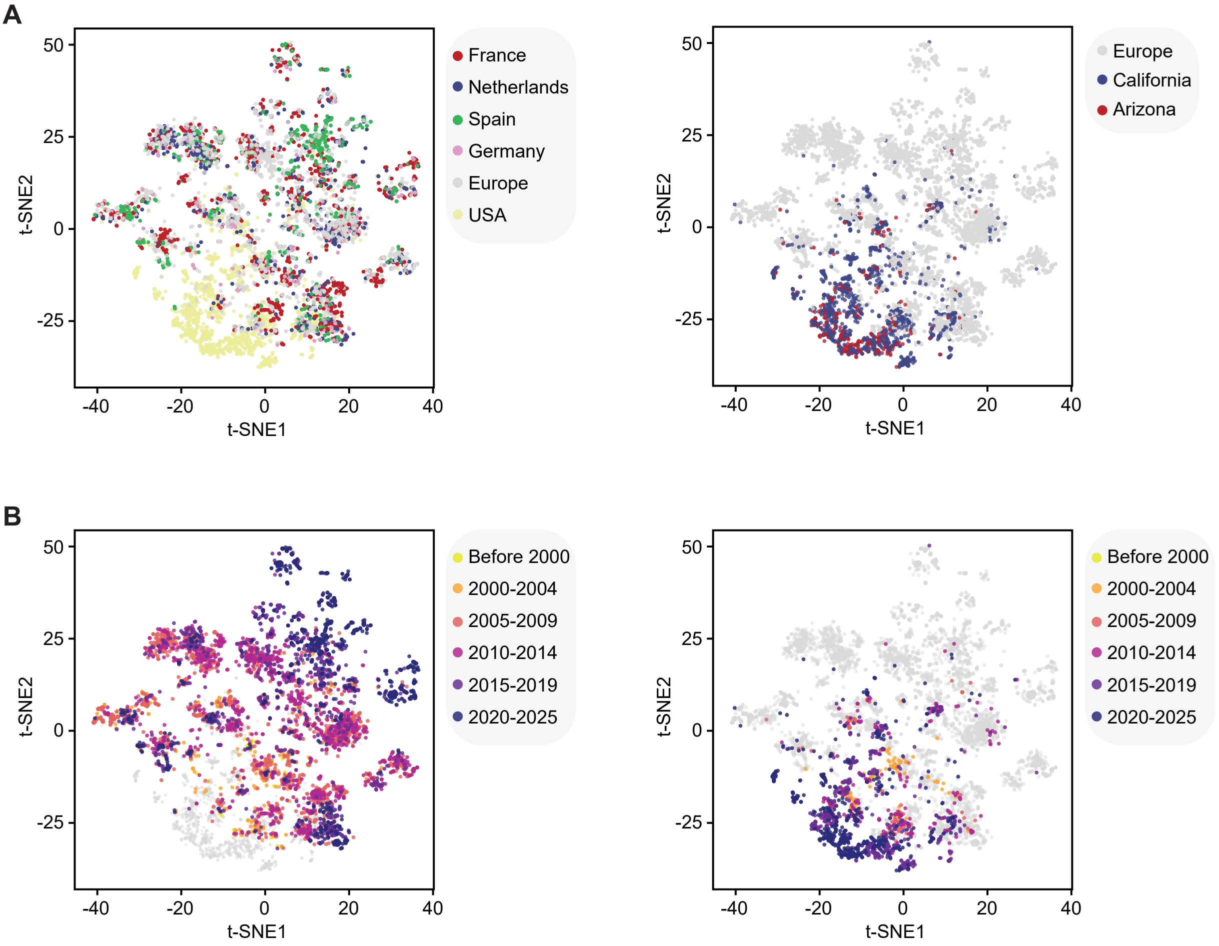


**Figure S1. Temporal and geographic distribution of virulence phenotypes revealed by t-SNE**

(**A**) t-SNE projection of virulence phenotypes from *Bremia lactucae* isolates based on pairwise phenotypic distances. Left: isolates are colored by geographic origin, with major European countries shown individually and all remaining European isolates grouped as Europe. Right: the same projection highlights isolates from California and Arizona against all European isolates shown in gray. (**B**) The same t-SNE projection colored by listed year grouped into five-year intervals. Left: European isolates are colored by listed year, with U.S. isolates shown in gray. Right: U.S. isolates are colored by listed year, with European isolates shown in gray.

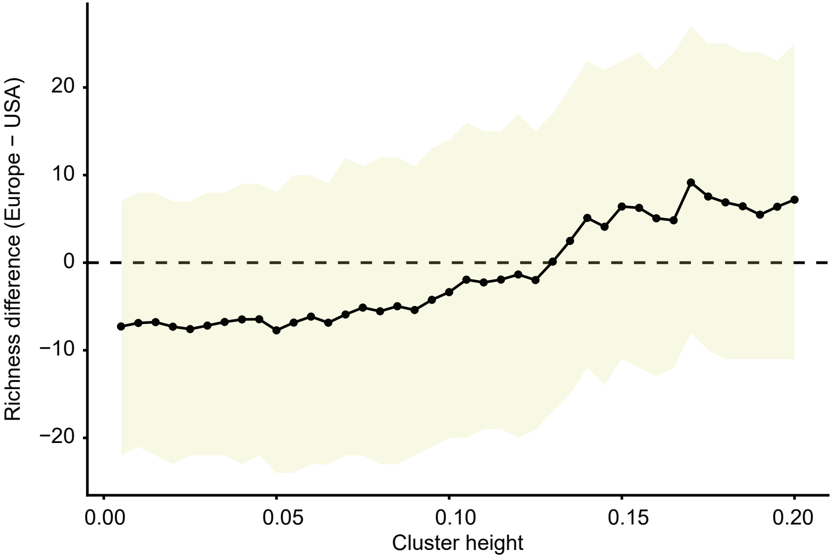


**Figure S2. Phenotypic richness between European and U.S. *Bremia lactucae* populations across clustering thresholds**

Isolates were clustered by complete-linkage hierarchical clustering of pairwise Gower phenotypic distances, and clusters were defined across heights from 0.005 to 0.20. At each clustering height, 250 isolates were randomly sampled from each region in 999 balanced subsampling replicates, and phenotype richness was calculated as the number of clusters represented in each subsample. Points and the solid line show the mean difference in richness between Europe and the U.S. (Europe - U.S.), and the gray envelope indicates the 2.5th-97.5th percentile range across subsampling replicates. Positive values indicate greater richness in Europe, whereas negative values indicate greater richness in the U.S. The dashed horizontal line indicates equal richness between regions.

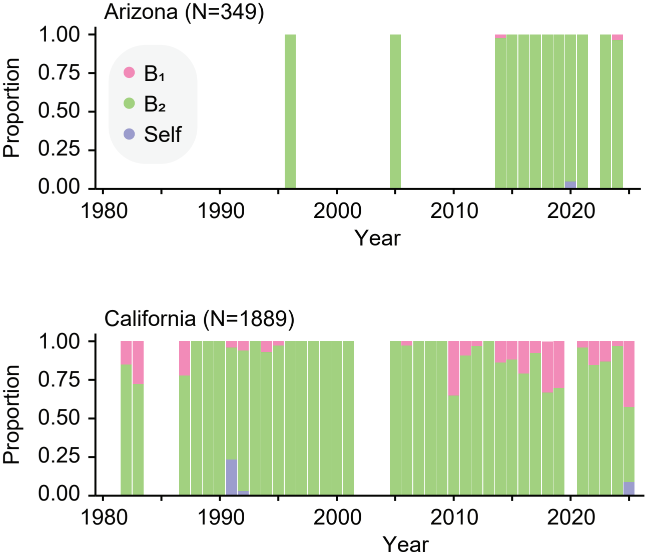


**Figure S3. Temporal distribution of mating types among Bremia lactucae isolates from Arizona and California**

For each year with 10 or more isolates with mating-type information, stacked bars show the proportion of isolates phenotyped as $B_1$, $B_2$, or self-fertile.

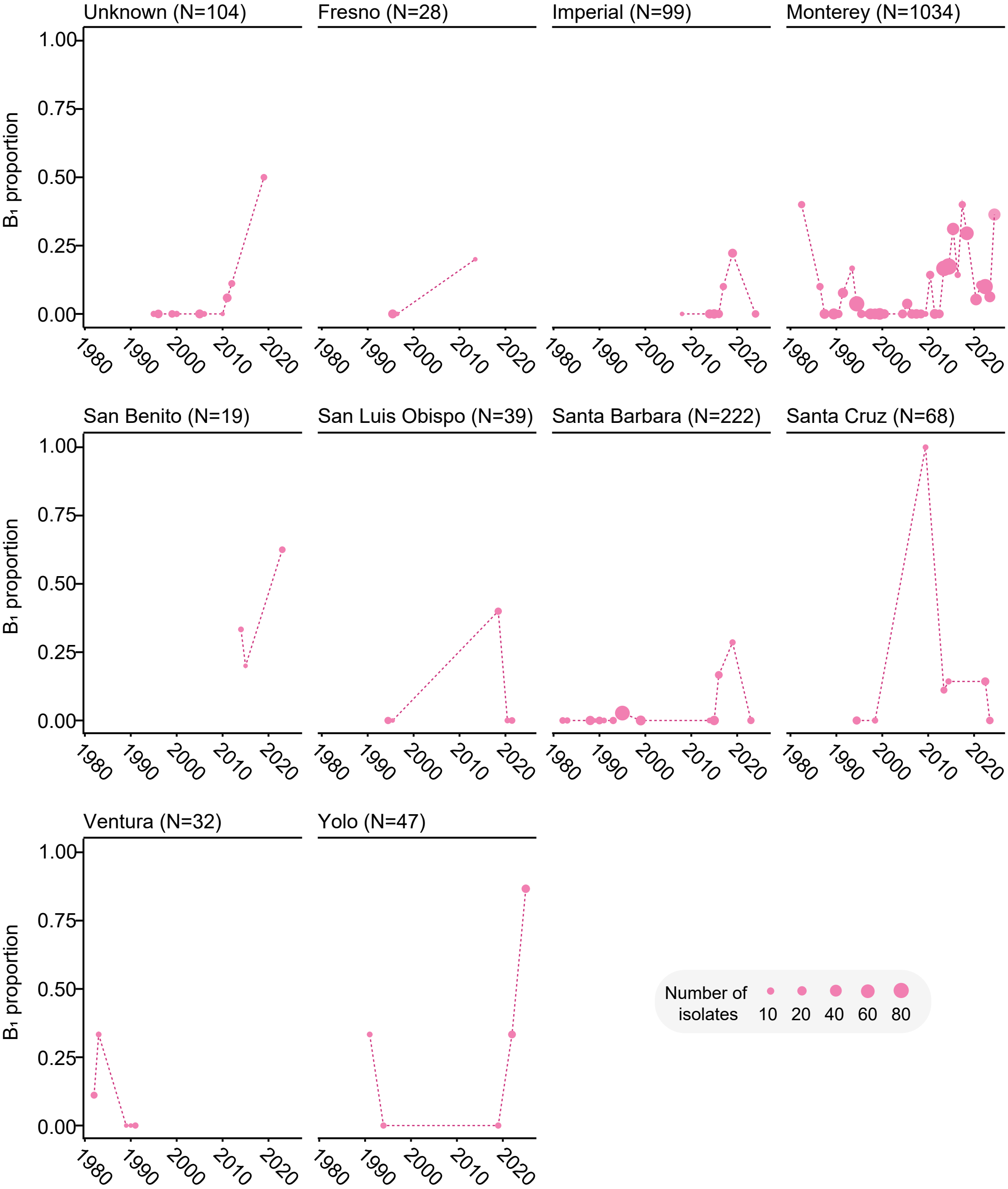


**Figure S4. Temporal dynamics of $B_1$ frequency across California counties.**

For each county-year with at least five isolates with mating-type information, points display the proportion of the $B_1$ mating type. The number of data points is indicated for each county (N).

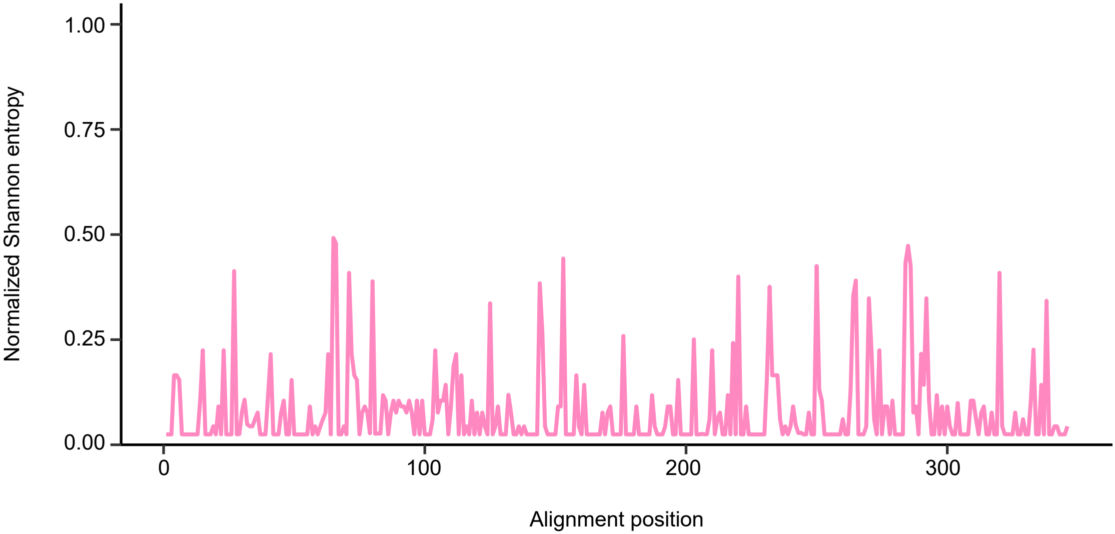


**Figure S5. Sequence diversity across the variable mitochondrial sites of *Bremia lactucae*.**

Normalized Shannon entropy was calculated for each of 346 variable positions. Entropy values were normalized such that 1 indicates maximum nucleotide diversity and 0 indicates perfect conservation.

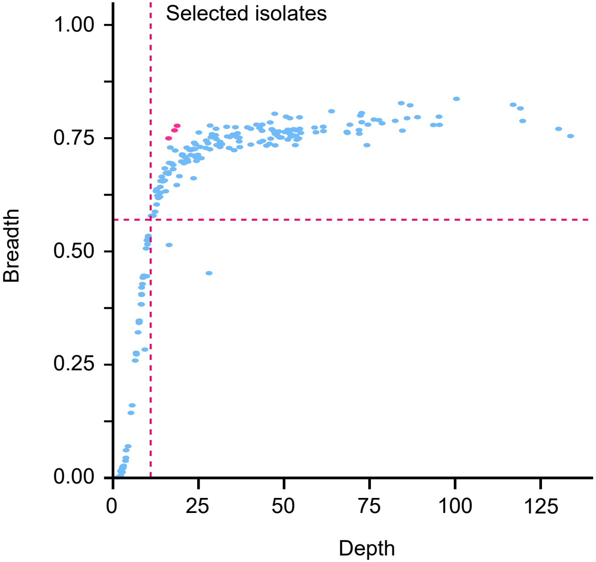


**Figure S6. Sequencing depth and genome coverage of Bremia lactucae whole-genome sequencing datasets.**

Mean alignment depth across the SF5 reference genome is plotted against the proportion of the nuclear genome covered by at least 10X sequencing depth for each dataset. Dashed lines indicate the minimum thresholds (mean depth ≥11× and ≥57% genome breadth at 10x) used for inclusion in downstream nuclear genome analyses. Pink points denote sequencing datasets generated from the SF5 reference isolate.

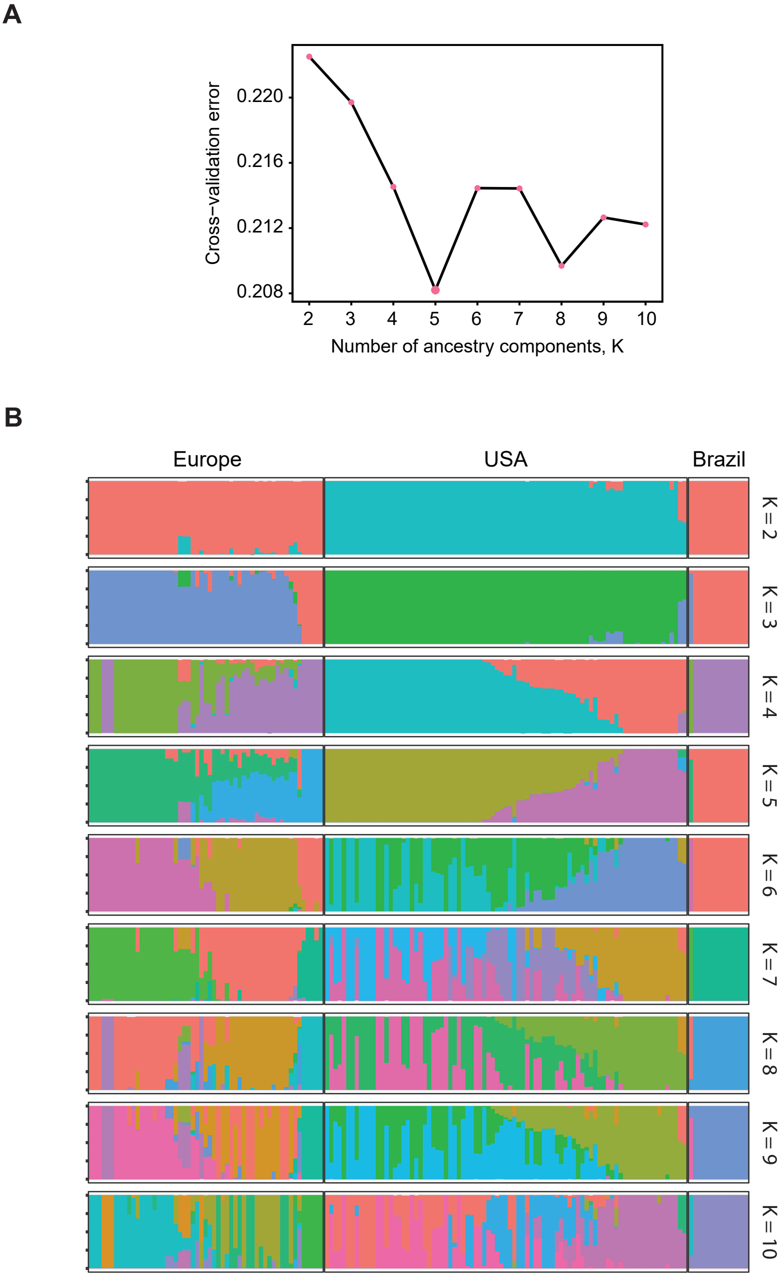


**Figure S7. ADMIXTURE model selection and ancestry inference.**

(**A**) Cross-validation error for ADMIXTURE analyses with the number of inferred ancestry components (K) ranging from 2 to 10. The lowest cross-validation error was observed at K = 5, which was selected for the primary analyses. (**B**) Admixture proportions for K = 2-10 grouped by geographic region. Each vertical bar represents one isolate, and colors indicate inferred ancestry components.

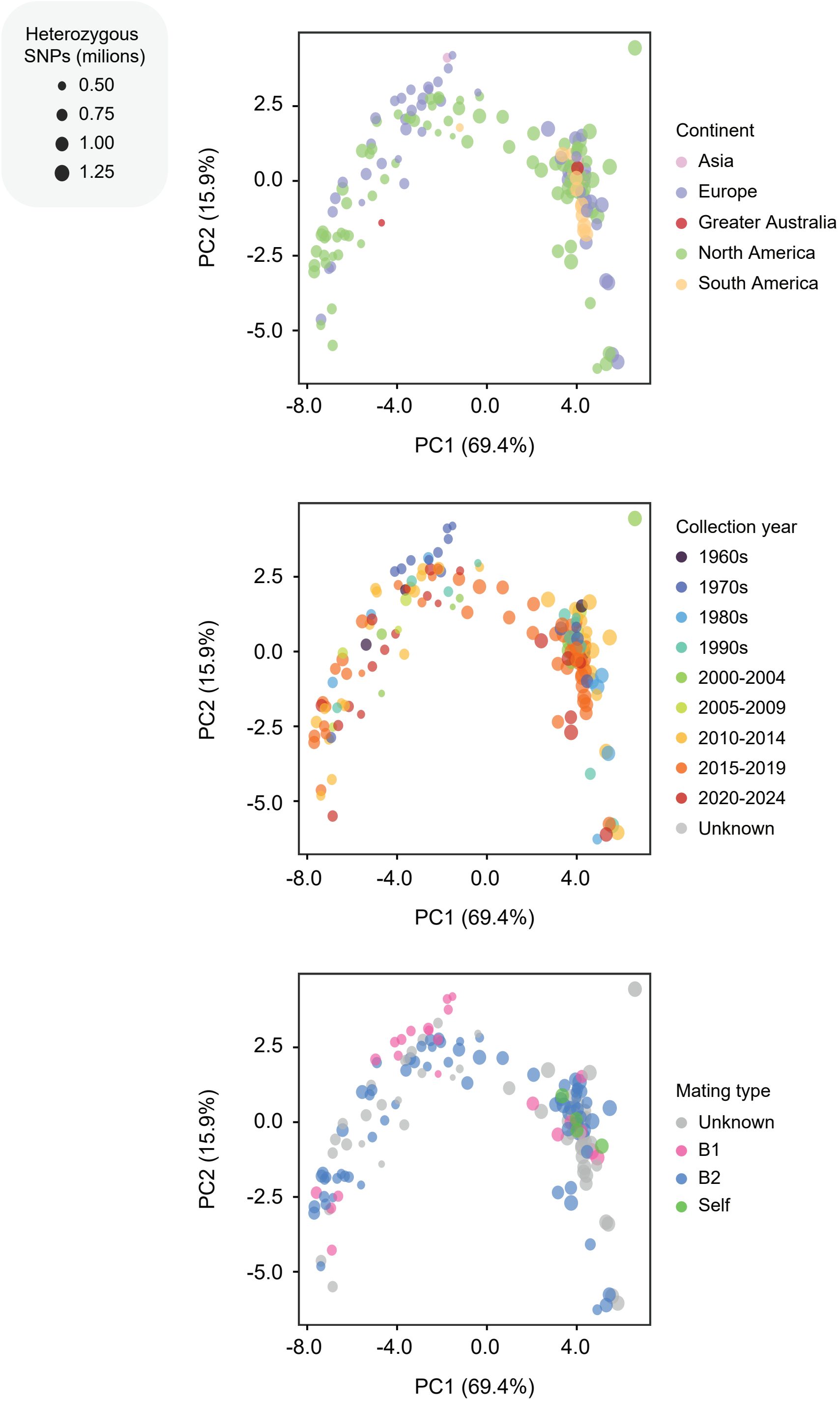


**Figure S8. Principal component analysis of genome-wide allele-balance profiles colored by isolate metadata.**

Each point represents one isolate, and point size is proportional to the number of heterozygous SNPs. Top: isolates colored by continent of collection. Middle: isolates colored by collection year, grouped into decade bins before 2000 and five-year intervals thereafter. Bottom: isolates colored by mating type.

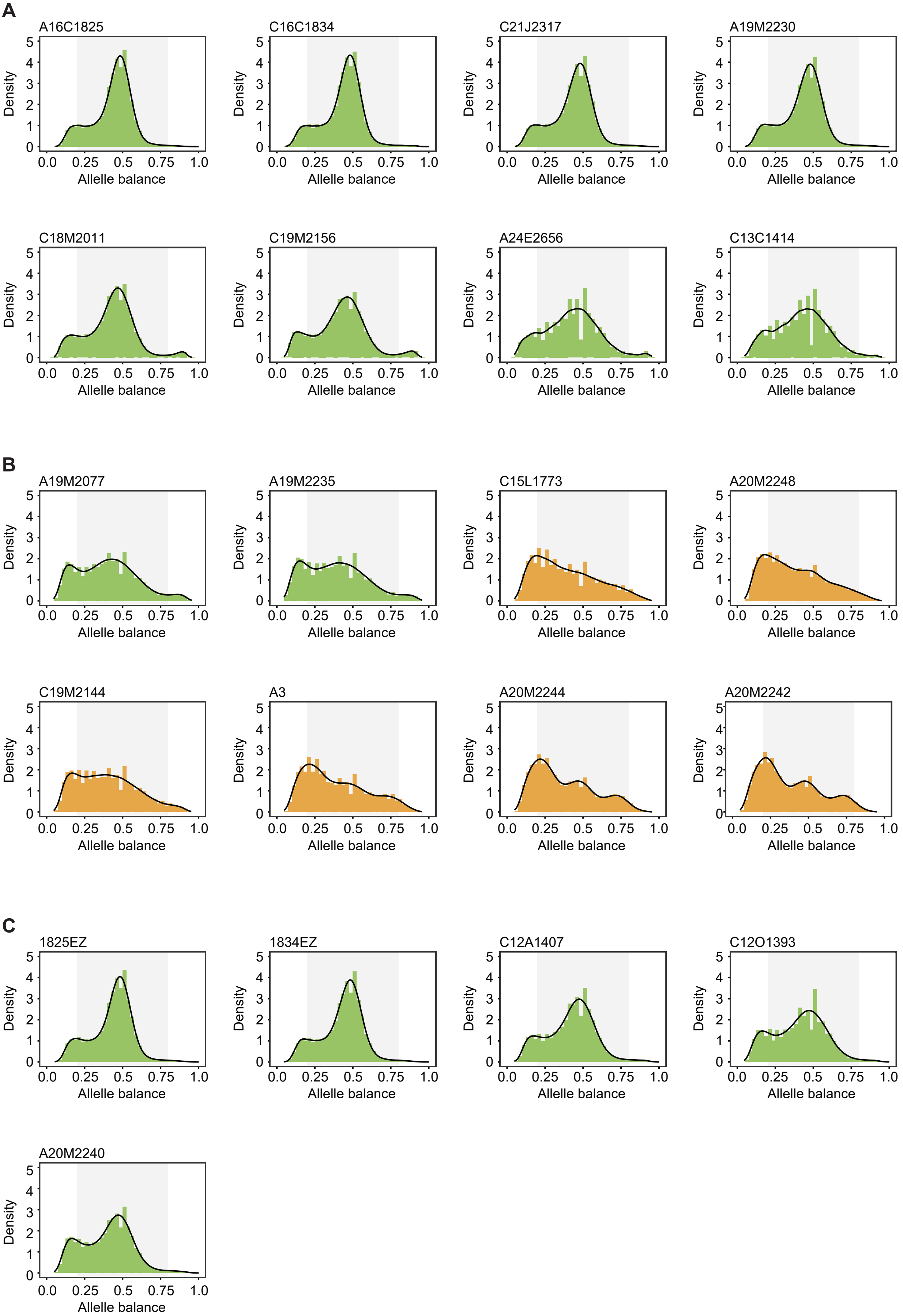


**Figure S9. Allele-balance density distributions for karyotic groups.**

Allele-balance density distributions for isolates assigned to (**A**) KG1, (**B**) KG2, and (**C**) KG3. Histograms show allele-balance values at heterozygous SNP sites, with smoothed density curves overlaid. Gray shading denotes the allele-balance interval of 0.2 to 0.8 used for PCA. Green and orange indicate isolates classified as homokaryotic and heterokaryotic, respectively, based on PCA of allele-balance profiles. Isolates A19M2077 and A19M2235 in KG2 were assigned to the ambiguous class in the final classification because their PCA-based assignments conflicted with classifications based on VCFvariance.

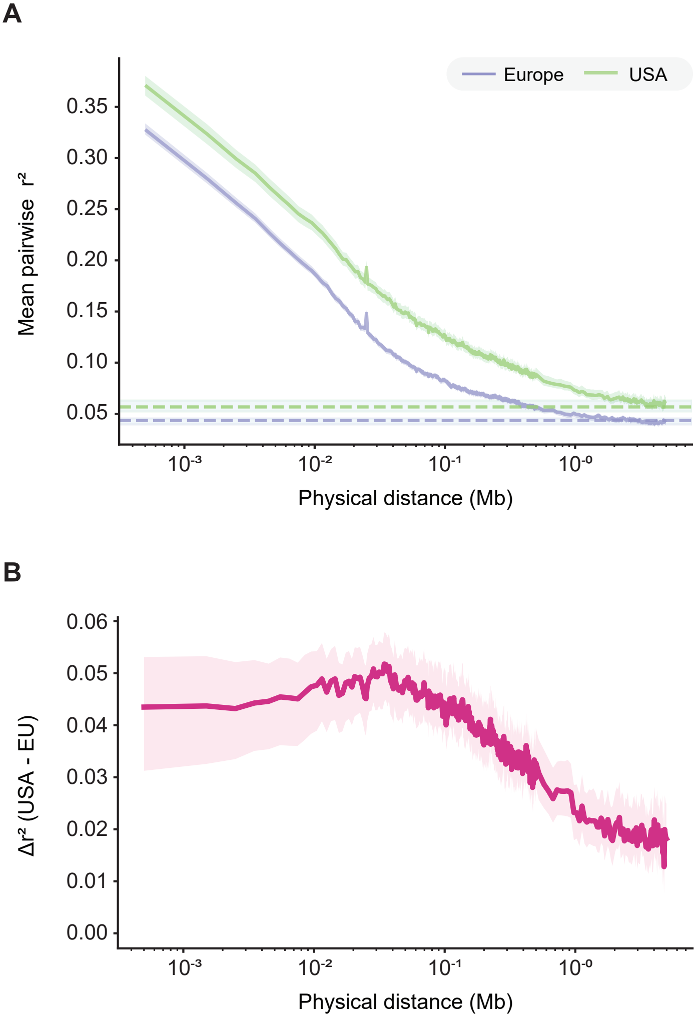


**Figure S10. Linkage disequilibrium decays more in European and U.S.**

(**A**) Linkage disequilibrium (LD) decay calculated from a shared SNP panel using repeated balanced subsampling of 50 isolates from Europe and the USA. For each subsample, mean pairwise $r^2$ was calculated within physical-distance bins; solid lines show the median across subsamples and shaded regions indicate the empirical 2.5-97.5% subsampling intervals. Dashed horizontal lines indicate the corresponding mean interchromosomal $r^2$ background for each population. (**B**) Difference in LD between U.S. and European populations across physical distance. The solid line shows the median paired difference across balanced subsamples and the shaded region indicates the empirical 2.5-97.5% subsampling interval. Positive values indicate greater LD in the U.S. population.

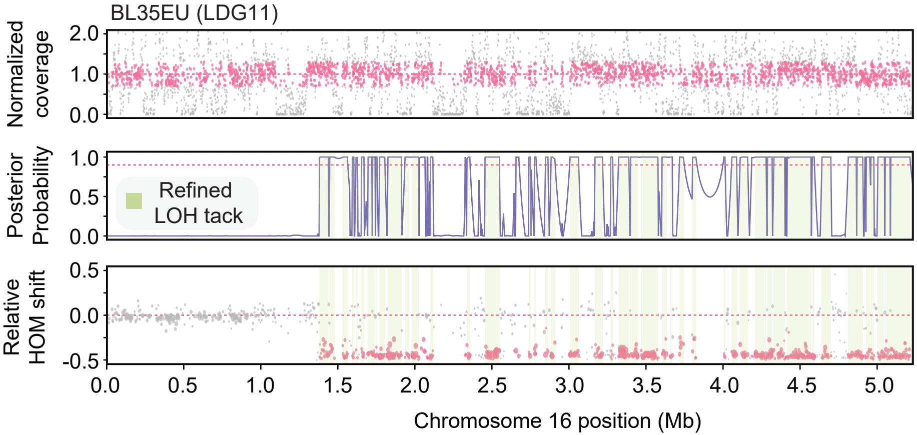


**Figure S11. Chromosome-scale loss of heterozygosity in European isolates**

Loss of heterozygosity (LOH) inference across chromosome 16 for the European isolates BL35EU compared to BL33EU (LDG11). From top to bottom, panels show normalized read coverage, posterior probability of the LOH-compatible state, and relative allele shift. Windows with normalized coverage of 0.7-1.3X were retained for LOH inference. Posterior probabilities were estimated using a hidden Markov model, with the dashed horizontal line indicating the detection threshold of 0.90. Inferred tracks were subsequently refined to account for interruptions associated with coverage-filtered genomic regions. Relative allele shift summarizes changes in allele balance in the focal isolate relative to its within-LDG comparator. Green shading denotes refined LOH-compatible tracks.
